# Cross-Validated Tree Species Map of a Mixed-Deciduous Woodland Generated Using UAV Imagery and Deep Learning

**DOI:** 10.64898/2026.12.09.772527

**Authors:** Georgios Voulgaris, Ella F. Cole, Sam J. Crofts, Ben C. Sheldon

## Abstract

Applying Deep Learning architectures to high-resolution Unmanned Aerial Vehicle (UAV) imagery offers new opportunities for fine-scale species-level forest mapping and monitoring. This paper presents a georeferenced tree species map for a well-studied temperate forest and the corresponding RGB orthomosaics, alongside a reproducible workflow for tree species mapping from UAV-derived imagery. We used UAV-acquired high-resolution RGB imagery for Wytham Woods, a 385 ha mixed-deciduous woodland in the UK, and applied Post-Processed Kinematic georeferencing to build orthomosaics with centimetre-level accuracy. We then systematically evaluated the ability of five state-of-the-art convolutional neural network architectures to classify canopy species, as well as testing multiple tile sizes (64–512 pixels squared), identifying a 128×128-pixel tiling strategy combined with a DenseNet architecture as the most robust configuration. Validation analyses reveal strong agreement between maps created independently using imagery from different years (2024 and 2025) and between model predictions and an existing ground-collected canopy composition dataset for the study site. In publishing this dataset, code, and workflow, we aim to support reproducible remote-sensing research and provide a valuable resource for researchers working on UAV-based species mapping and broader ecological and evolutionary questions that require fine-scale habitat data.

## Background & Summary

A major challenge in ecology is obtaining environmental and ecological data at the correct intrinsic scale – the scale at which ecological phenomena and organism-environment interactions operate [1, 2]. Collecting data in situ is labour intensive and often requires expertise in species identification, making it difficult to do at scale. The pairing of high-resolution remote sensing data and Deep Learning techniques offers a powerful approach for mapping environmental landscapes at appropriate spatial scales [3]. This approach was pioneered by agronomists to detect and map crop health [4], but is increasingly being applied to more complex natural or semi-natural environments [5, 6, 7]. In recent years, there has been increased interest in mapping forest canopy at the species and individual-tree level [8]. Making data from such studies freely available is hugely valuable both for deep-learning research – where fine-scale forest datasets can be used to test and train models - and for addressing a wide range of ecological questions relating to diversity of forest trees and their effects. In this paper, we publish high-resolution (centimetre) RGB imagery for a 385 ha mixed-deciduous temperate woodland, a Deep Learning species classification pipeline and annotated images, and the resulting canopy species classifier maps.

Unmanned aerial vehicles (UAVs) carrying high-resolution cameras are increasingly being used to map forest habitats [8, 9]. Using UAVs as a remote sensing platform rather than satellites has the advantages of superior spatial resolution of images, flexibility in timing and location of data collection, and insensitivity to cloud-related noise due to UAVs flying below cloud level. Technological advancements in UAVs and related analytical tools in recent years have continued to improve their utility for spatial ecology. In the last 10 years, fixed-wing UAVs have become commercially available, which are faster and more efficient than traditional multi-rotors, allowing researchers to survey much larger study areas. In addition, over the last 5-10 years, UAV platforms have started utilising Post-Processed Kinematic (PPK), a GNSS positioning technique that applies corrections from a stationary reference receiver to calculate the precise position of the camera at the instant each photograph is taken, allowing images to be accurately georeferenced for photogrammetric processing without the need for ground control points. This technology is particularly beneficial for mapping forest environments, where the structural complexity and lack of linear features make photogrammetric processing challenging, and a continuous closed canopy can mean that ground control points cannot be used.

The rapid growth in high-resolution remote sensing data has created a corresponding need for automated image analysis methods. Identifying and mapping tree species across large forested areas from RGB imagery remains challenging due to the complexity of natural canopies and the sheer volume of imagery generated by modern remote sensing platforms. Consequently, Deep Learning methods have become central to vegetation and forest mapping, with four main approaches emerging from the literature: classification, semantic segmentation, object detection, and instance segmentation. For classification, the works of Onishi and Ise [10] and Onishi et al. [11] perform tree identification and mapping by employing RGB UAV images and Convolutional Neural Networks (CNN). The need for pixel-level accuracy led to the implementation of semantic segmentation techniques, where current literature largely relies on UNet variants [12], ranging from basic implementations [13, 14, 15, 16, 5] to transformer-enhanced architectures [17, 18, 19]. Due to challenges associated with crown overlap, occlusions, heterogeneous illumination conditions, cast shadows, and domain shift caused by seasonal and site-specific variation [20, 21, 22], together with current model constraints [23], the literature has started shifting towards specialised modules such as dilated convolutions and pyramid pooling [24, 25], with more recent work suggesting specialised architectures such as PerceptiveNet, as proposed by Voulgaris [23].

The need for capabilities that enable the geolocation and identification of individual trees, while also incorporating data from a variety of tree species, pushed the adoption of object detection methods, as seen in the work of Beloiu et al. [26]. However, such methods do not allow for the segmentation of tree crowns with great accuracy at the pixel level, as seen in the semantic segmentation methods above. Instance segmentation is a two-stage process that combines object detection with semantic segmentation by first detecting an object in a scene and then segmenting the pixels in the region of interest (ROI). Works by Ball et al. [27], Yu et al. [28], Hao et al. [29], Hu et al. [30], Braga et al. [31], and Ocer et al. [32] predominantly rely on Mask R-CNN [33] for individual tree crown delineation from UAV and satellite imagery, with recent adaptations incorporating multimodal inputs (e.g. CHM, DSM, NDVI), multiscale feature fusion, and synthetic training data to address scale variation, shadow interference, and limited annotation availability.

However, several of these studies highlight persistent limitations that affect segmentation performance in complex forest environments: Braga et al. [31] report that the presence of shadows negatively impacts tree crown delineation and detection (TCDD) accuracy, Hu et al. [30] note that complex backgrounds and non-distinctive canopy characteristics degrade current state-of-the-art model performance, and Ocer et al. [32] identify scale variation arising from differing UAV flight heights as a further source of error. Relatedly, Cao and Zhang [15] note that classifying tree crowns is complicated by limited spectral separability between species, though Deep Learning methods are comparatively effective at extracting salient discriminative features to distinguish between them. Given these compounding challenges and the scale of annotation required to adequately represent the 20 vegetation classes across our study site, we instead adopt a tile-based classification approach, applying a CNN classifier to fixed-size image tiles centred on individual tree crowns. As illustrated in Figure 9, tile size directly governs the trade-off between crown coverage and label purity: smaller tiles risk capturing only a small fraction of a crown, while larger tiles increasingly incorporate neighbouring crowns and canopy gaps. This approach reduces annotation burden relative to pixel-wise segmentation while still enabling per-crown species assignment, with tile size selected to balance these competing effects (see Methods).

In this paper, we describe the workflow for collecting and processing remotely sensed UAV imagery of a well-studied temperate woodland in Oxfordshire, UK, and generating canopy species classifier maps using these data. The data presented in this paper are organised into three distinct types. First, high resolution Red-Green-Blue orthomosaics of the study site collected for two consecutive summers (2024 and 2025). Second, the data used to train, validate, and test CNN classifier models, comprising more than 2000 manually delimited polygons, each assigned to one of 23 canopy species or land type classes. We also include a shapefile containing more than 1500 ground-truthed individual tree crown polygons. The final data type is the canopy species classifier maps, generated independently for 2024 and 2025. These are readily useable georeferenced maps that can be easily integrated into other research projects. In addition to these datasets, we provide a reproducible workflow and associated code.

We conducted this study using data collected for Wytham Woods, a mixed-deciduous forest in South-east England. The woodland is a biological Site of Special Scientific Interest (SSSI) and research site that has been owned and managed by the University of Oxford since 1942. The research conducted in Wytham is diverse and the site is considered unparalleled as a place of sustained ecological research that has spanned more than three quarters of a century [34]. Past and present research addresses a variety of ecological topics, often using long-term studies, ranging from woodland composition and canopy dynamics to a diverse range of questions concerning population biology, life-history variation, behavioural ecology, disease transmission, and evolutionary dynamics [35]. The woods have also been the site for an extensive molecular catalogue of eukaryotic, particularly invertebrate, species (sequencing over 2000 species to date) as part of the Darwin Tree of Life Project [36]. Research at Wytham often links into wider national and international research networks such as the UK Environmental Change Network [37] and the international ForestGEO network [38] and SPI-birds network [39], allowing researchers to explore the extent to which findings vary across different environments.

Our motivation for describing and publishing the datasets and workflow presented in the paper is threefold. First, in publishing high resolution, high accuracy maps of species distribution for Wytham Woods, we aim to provide a resource that will be valuable to the many researchers – current and future – that study a diverse range of ecological and evolutionary topics using the Wytham study site. For example, canopy maps can facilitate the study of the spatial organisation of tree species in mixed forests, as well as the consequences of these distributions for trophic interactions such as pollination, herbivory and parasitism. Such maps can also be used, together with information on species-specific environmental sensitivity (e.g. spring leaf-out timing in response to temperature) to model how temperate woodlands will respond to environmental change. By providing orthomoasics for two time points (summer 2024 and summer 2025), this dataset allows for analysis of temporal change, such as that caused by tree disease. Ash dieback, which results from infection by the invasive fungus *Hymenoschyphus fraxineus*, was first detected in Wytham in 2017 and now affects a significant proportion of the ash trees in the woods [35]. This disease has a high mortality rate (50% - 70% of trees die within five years of becoming infected, [40]) and is likely to significantly change British tree communities in coming years, given that ash is the most common species in non-woodland habitats and the third most common broadleaved species in woodlands [41]. The canopy species maps published in this paper, which include a “dead branch” class, could be used to advance our understanding of both the development of dieback and how this disease spreads across landscapes.

Second, we aim to support reproducible remote-sensing research by providing a useful resource for researchers working on vegetation mapping. An area of remote sensing where we believe these data may be particularly useful is in testing and validating classification models conducted on satellite data [42]. Third, these data provide a valuable resource for the Computer Vision (CV) community. The centimetre-resolution RGB imagery, extensive canopy annotations, and full woodland coverage offer a rare fine-grained classification benchmark in a complex natural environment, supporting research on texture- and structure-based visual recognition. Because the dataset includes both labelled and unlabelled tiles, multi-year imagery, and complete geospatial metadata, it is well suited for developing and evaluating methods in domain adaptation, semi-supervised learning, robustness to natural variation, and spatially explicit Deep Learning architectures. The presence of realistic outdoor variation, including shadows, understory clutter, dead foliage, mixed vegetation, and non-vegetation classes, provides a challenging test bed for uncertainty estimation, out of distribution detection, and confidence aware classification. The reproducible end-to-end workflow, from orthomosaic generation to rasterised predictions, makes the dataset a practical benchmark for geospatial machine-learning pipelines and GIS–CV integration.

## Methods

### Study Site

This study was carried out at Wytham Woods, a mixed-deciduous woodland, located 5 km northwest of Oxford, UK (51°46’N, 1°20’W, UK National Grid: SP 46 08). Wytham Woods is 385 ha in size, consisting of a mosaic of ancient semi-natural woodland, regenerated secondary woodland and planted stands of different ages with small areas of grassland and scrub [35]. The canopy is largely composed of broadleaf species, dominated by common ash (*Fraxinus excelsior*), pedunculate oak (*Quercus robur*), sycamore maple (*Acer pseudoplatanus*), and European beech (*Fagus sylvatica*) [43]. Wytham Woods is situated on a hill (altitude range 60 – 165 m), with thin soil over Corallian limestone at the top and deeper clay soil on the lower slopes [34].

### Data Acquisition

#### Remotely Sensed Data

We collected high-resolution RGB imagery for the study site during summer 2024 and summer 2025 by flying a fixed-wing UAV (WingtraOne Gen II, Figure 1) carrying a RGB camera (Sony RX1R II, Figure 1) at 90 metres above ground level, resulting in a ground sampling distance (GSD) of c. 1.12 cm per pixel. Due to the size of Wytham Woods and the fact it is situated on a hill, the study site was divided into five flight areas to allow the pilot to maintain line of sight with the UAV (total area covered by flights=445.79 ha, total area of woodland covered by flights=378.89 ha, see Figure 2). Due to logistical reasons, the flight area did not cover several small areas of the study site (The Mount and Brogden’s Belt). The UAV followed a pre-determined flight path, adjusting altitude at the end of each leg to fly in parallel to terrain topography and thus minimise variation in GSD over the survey area. To facilitate image stitching, given the complexity of the environment (dense woodland), images were captured with 81% front and 75% side overlap between consecutive and adjacent images. The UAV was fitted with a high-precision multi-constellation GNSS board and antenna allowing us to apply Post-Processed Kinematic (PPK) geotagging to each captured image. This meant we could correct for GNSS signal propagation errors (e.g. atmospheric interference) and achieve high precision georeferencing of the images, maximising the accuracy of photogrammetric processing. PPK geotagging of images was done using raw GNSS data in RINEX format, captured by an Emlid Reach RS2+ GNSS module (Figure 1) placed at the centre of the study site at a known location with unobstructed view of the sky 30° above the horizon, meeting manufacturer placement guidelines. This location was georeferenced to sub-cm-level accuracy by placing the Emlid Reach RS2+ and logging raw GNSS data in RINEX format for 4 hours. These logs were combined with RINEX data from an Ordnance Survey Net Station 6.7km away in Emlid Studio using static processing.

**Figure 1:**
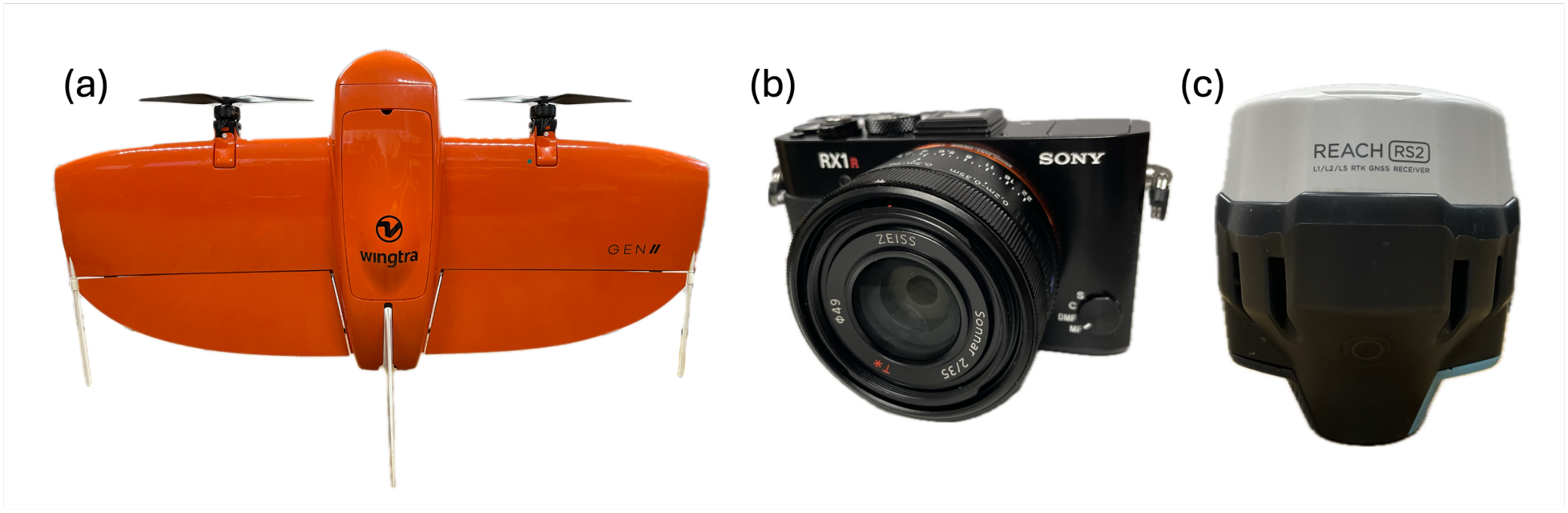
Equipment used to aquire remotely sensed data. (a) WingtraOne Gen II fixed-wing UAV, (b) Sony RX1R II RGB camera, and (c) Emlid Reach RS2+ GNSS receiver unit.

**Figure 2:**
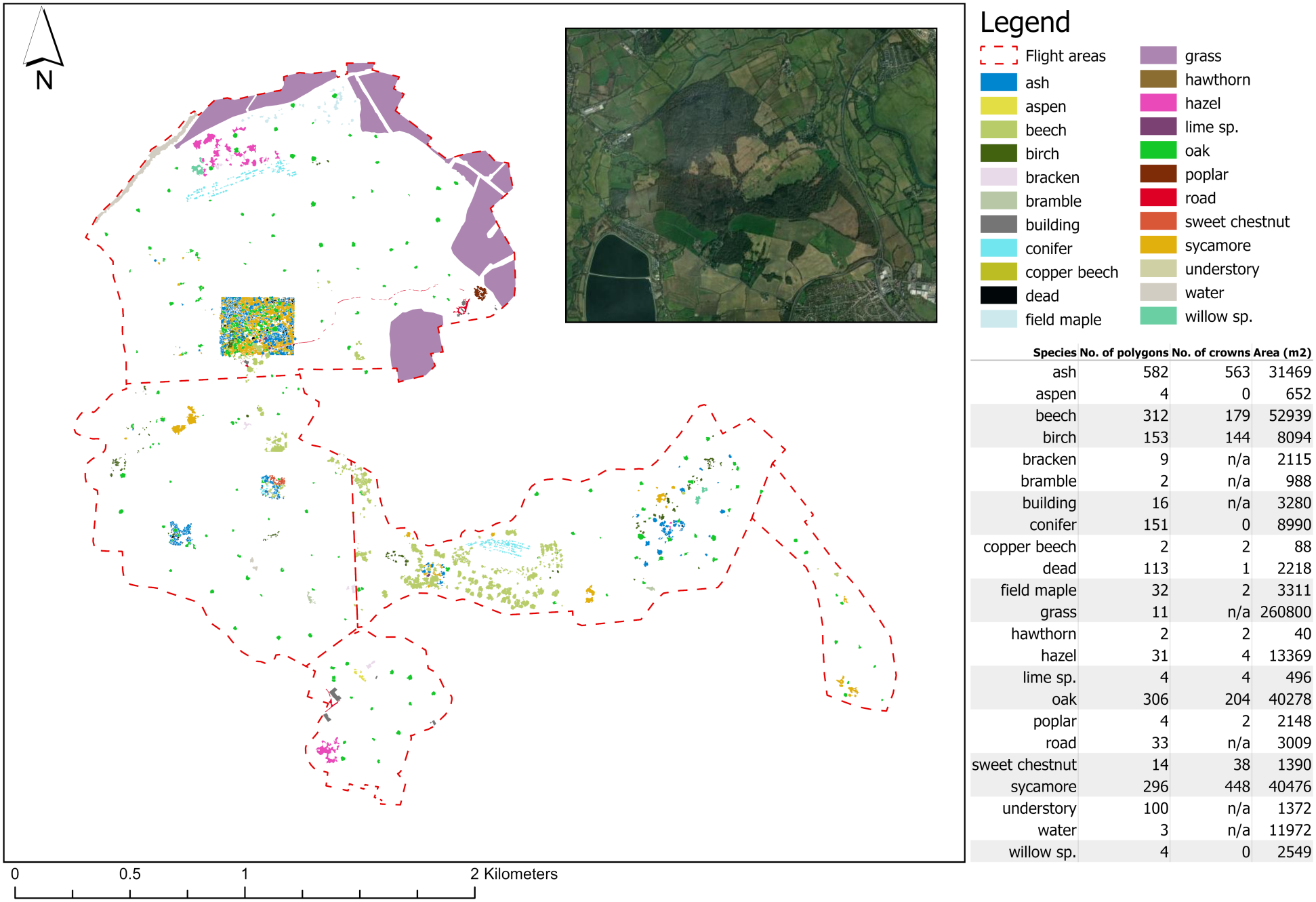
Map of Wytham Woods showing the five flight areas (outlined with a dashed red line, total area=445.79 ha) and locations of the training and test data (colour denote class, see legend). Inset image shows Wytham Woods and the surrounding area. Table shows the number of polygons, number of delimited individual tree crowns and total area delimited per class. Satelite image source: Esri, DigitalGlobe, GeoEye, i-cubed, USDA FSA, USGS, AEX, Getmapping, Aerogrid, IGN, IGP, swisstopo, and the GIS User Community.

Flights were carried out 2.5 hours either side of solar noon in overcast conditions to reduce shadowing and keep lighting conditions constant. Where possible, flights were carried out when wind speeds were low to ensure stable flight of the UAV and minimise movement of the canopy. All data was collected between 12th July – 2nd September 2024 and 16th June – 17th July 2025. Separately, we collected time series of multispectral data for this study site as part of an investigation of spatial determinants of phenological variation, but do not present it in this paper.

#### Ground Data

To create a training and testing dataset for our classifier models, we manually delimited individual tree crowns of known species (N=1670, total area: 86,724m2) as well as additional class “patches” (N=514, total area: 405,321m2, see Figure 2). The majority of the individual tree crowns (N=980, total area: 39,130 m2) were located in a six-hectare section of the woodland, where the locations of all stems with a diameter-at-breast-height (DBH) of 1 cm or greater have been previously mapped as part of the Forest Global Earth Observatory (ForestGEO, [44]). In total there were 23 distinct classes made up of 14 deciduous tree species classes, a conifer class, a dead branch class, four understory and ground vegetation classes, and three non-vegetation classes (see Figure 2 and Figure 5). Individual tree crowns and some tree species patches were delimited in the field by viewing the UAV RGB imagery on a tablet while visually assessing the canopy in situ to establish crown edges. Crown polygons were digitised and overlayed onto the orthomosaics in ArcGIS Pro version 3.2.0 (Esri Inc., Redlands, CA, USA) and then converted into shapefiles. Class patches were delimited using the imagery alone.

### Dataset Processing Steps

#### Orthomosaic Generation

PPK geotagging was performed in WingtraHub version v2.8.2 (Wingtra AG, Zurich, Switzerland) using the GPS corrections Emlid Reach RS2+ base station, in the form of RINEX files. These geotagged images were stitched into georeferenced orthomosaics using PIX4Dfields version 2.4.3 (Pix4D SA, Prilly, Switzerland).

The woodland was divided into five flight areas for logistical reasons (see above) and the image dataset for the whole woodland was too large to stitch in a single batch due to processing constraints, therefore five orthomosaics were output from Pix4D Fields in GeoTIFF format. These rasters had differing extents, cell alignment and cell sizes, as well as overlapping areas with low quality edge data. To generate a standardised input for our CNN models, which could then generate continuous predictions across the whole woodland, we reprocessed the five rasters into a single raster dataset in ArcGIS Pro 3.6.0. To do this the five rasters needed resampling to ensure matching cell size (1.168 cm/pixel), cell alignment and clean pixel level boundaries between rasters to exclude the low-quality overlapping edge data, before being merged into a single raster dataset. The boundaries between the flight areas were defined using a shapefile that had been used when flight planning. Each of these flight area polygons was converted to a raster mask with a consistent cell size and alignment taken from a designated master raster. Using the “Extract by Mask” tool, each of the five flight areas was clipped by its corresponding mask to a clean boundary and resampled, using the nearest-neighbour approach to minimise change in pixel values that can be introduced by other resampling methods (e.g. bilinear). Because our classification model workflow required ”no data” areas to be defined with a value of 0 across all RGB bands, the five flight areas were also remapped to convert all cells with a valid band value of 0 to 1 using “Remap”. Finally, a blank target raster dataset was generated using “Create Raster Dataset” ensuring all raster properties matched the five input rasters. Then “Mosaic” was used to merge the multiple rasters into a single continuous output (see Figure 3 for schematic demonstrating this workflow).

**Figure 3:**
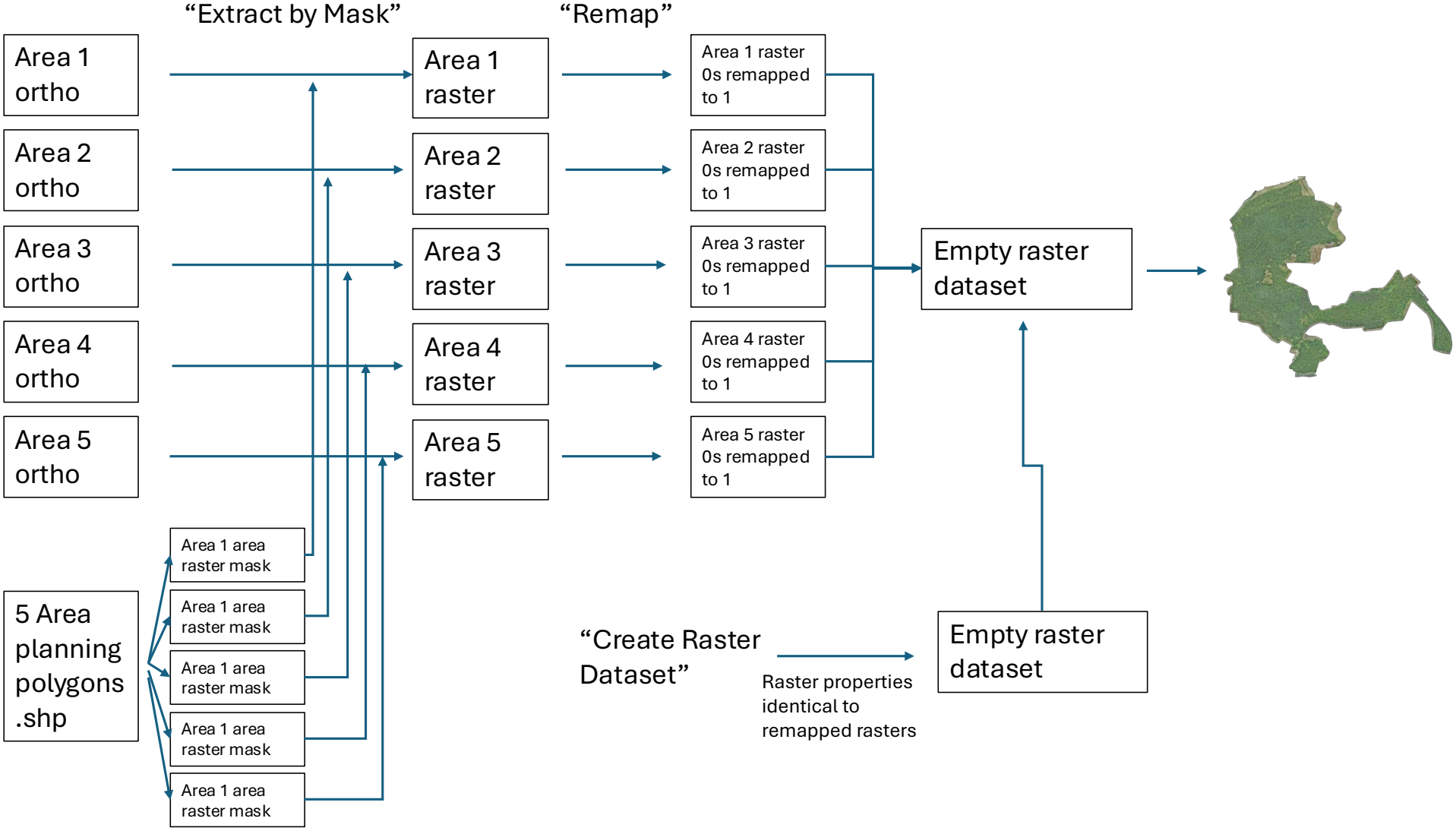
Schematic showing how the five orthomosaics were combined to create a single raster.

#### Model Training

All models were trained for 150 epochs (based on when train/validation results stopped improving), using Adam Optimiser and a weighted Cross Entropy loss, defined as 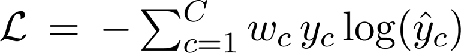, where *w_c_* is the class weight and *ŷ_c_* the predicted probability for class *c*, as summarised in Table 1. The dataset split was 80% for train/validation purposes (out of which 80% train and 20% validation) and 20% for testing. To tackle class imbalance and ensure classifiers were not biased towards the majority class, stratification was applied to the data. The only data augmentations applied during training were geometric transformations, namely, rotation with 90% probability, horizontal and vertical flip with 50% and 10% probabilities respectively. All models were trained over five independent data splits.

**Table 1:** Training Configuration.

| Parameter | Value |
|---|---|
| Epochs | 150 |
| Batch size | 90 |
| Optimiser | Adam |
| Learning rate | 1 × 10<sup>−4</sup> |
| Loss | Cross-Entropy |
| Augmentation | Rotation (0.9), H/V flip (0.5/0.1) |
| Repeats | 5 independent splits |

#### Dataset Generation and Pre-Processing

A custom Python-based geospatial processing workflow was developed to extract tree species image patches from UAV-derived orthomosaic files using co-registered vector tree-species annotations, ensuring spatial consistency between raster and vector data. The workflow (Figure 4) was designed to preserve geospatial integrity while producing fixed-size inputs suitable for machine learning applications.

**Figure 4:**
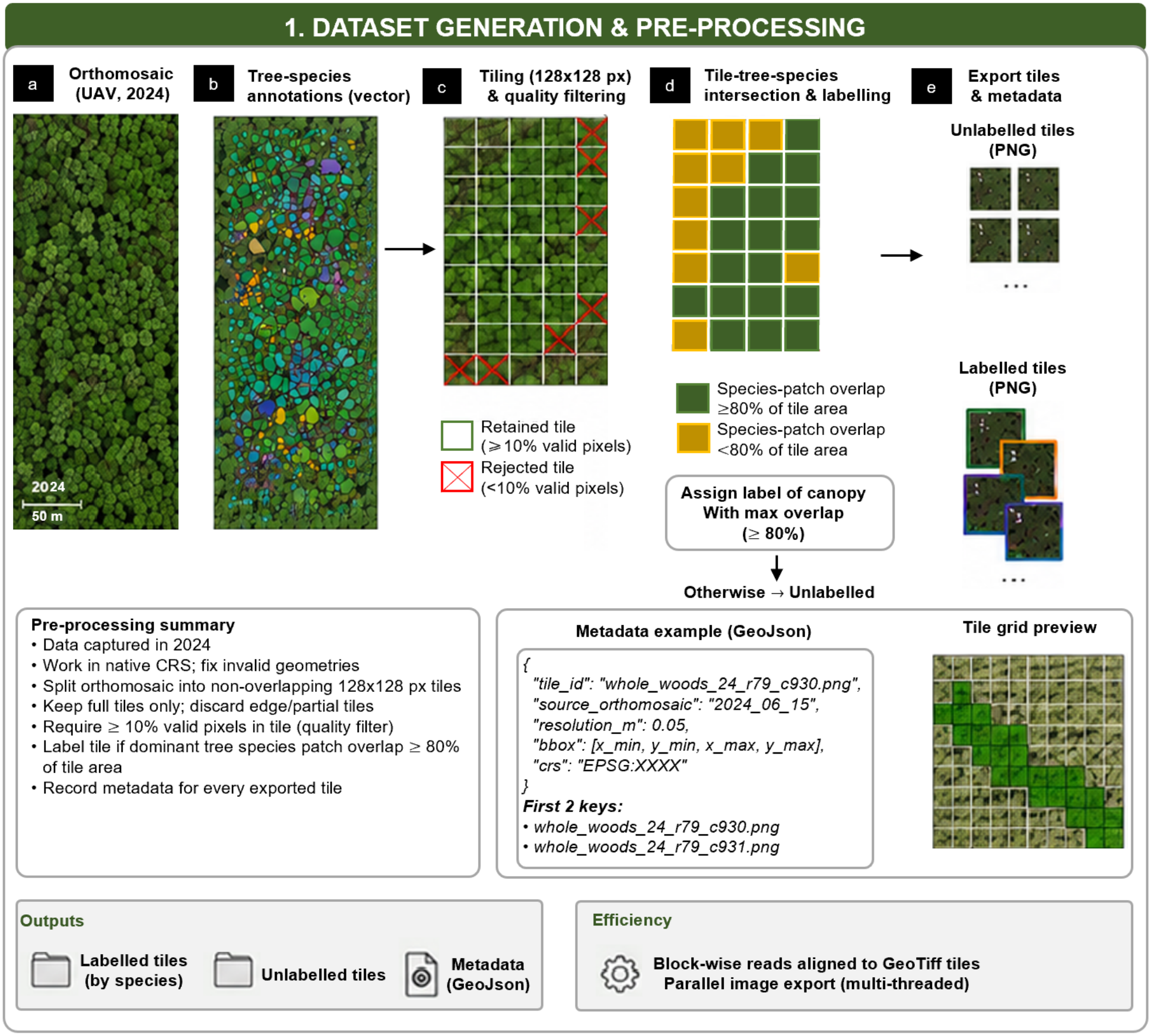
Workflow for Tree-Species classification from UAV orthomosaic imagery, including tile generation, labelling, and dataset metadata GeoJSON creation.

All orthomosaic files were processed in their native coordinate reference system (CRS), with vector tree-species annotations reprojected to match the raster CRS prior to analysis. Invalid geometries were corrected using topology-preserving operations to ensure robust spatial intersection.

Each orthomosaic was partitioned into a regular grid of non-overlapping image tiles of size 128×128-pixels (see Technical Validation section for model performance comparison of different tile sizes, Figure 5). Tile boundaries were defined directly in raster space, anchored at the top-left origin and derived from the raster affine transform. Only full tiles were retained; partial edge tiles were discarded.

**Figure 5:**
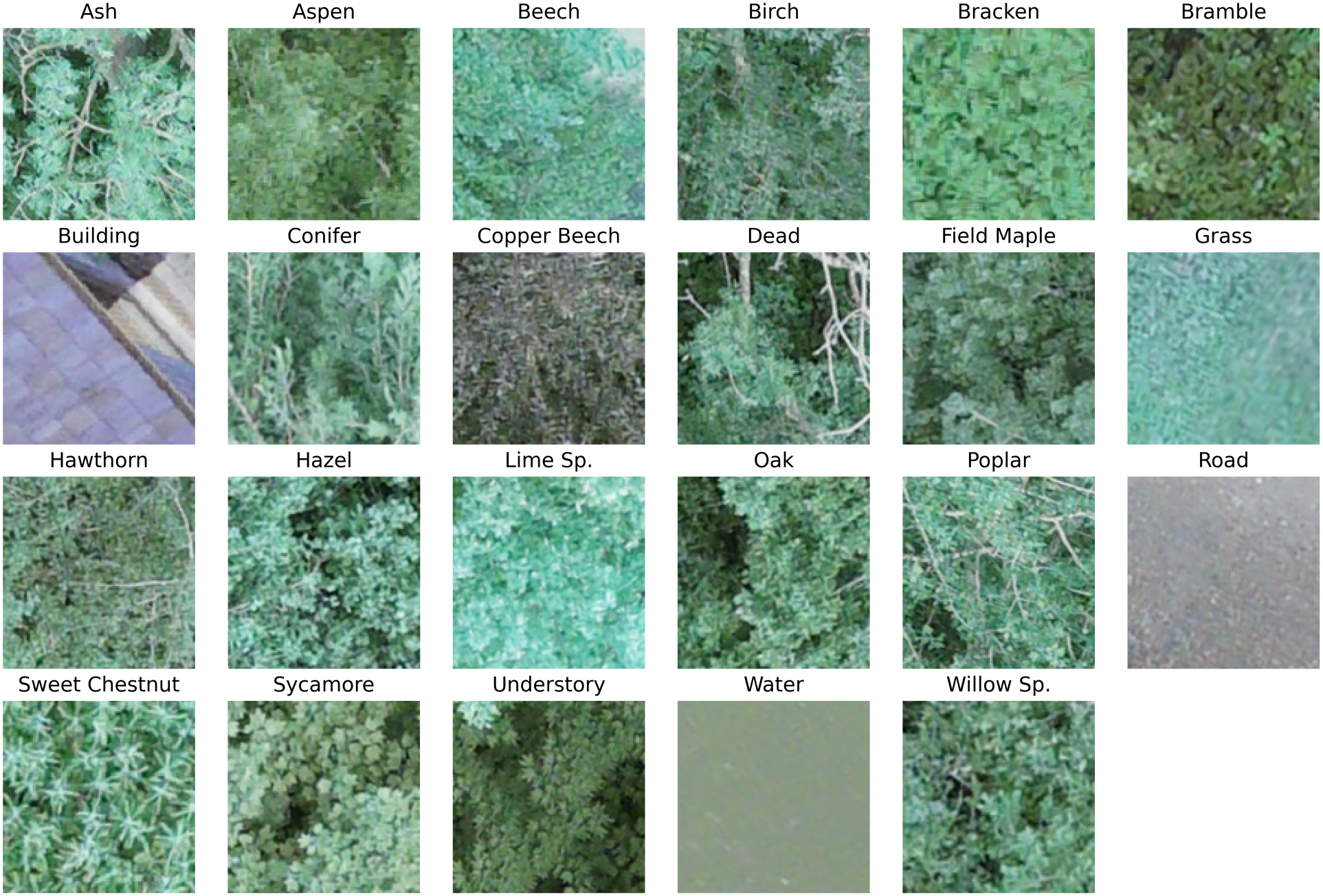
Representative 128×128 pixel image tiles from the labelled dataset, showing examples of tree species, understory, and non-vegetation classes used for model development.

For each tile, valid data coverage was assessed using raster masks derived from the orthomosaic. Tiles with insufficient valid pixel coverage (*<* 10%) were excluded. Spatial intersection between tiles and species polygons was evaluated using a spatial index to minimise computational overhead. A tile was assigned to a species class based on the tree-species-patch polygon with the highest area overlap. To ensure label purity, only tiles with a minimum tree-species-patch coverage threshold (*≥* 80% of tile area) were retained as labelled samples. Tiles intersecting tree-species patches but not meeting this threshold were treated as unlabelled. Additional filtering ensured that a sufficient proportion of valid pixels existed within the tree-species-patch footprint to avoid artefacts from NoData regions.

Labelled tiles were exported as Red Green Blue (RGB) PNG images and organised into species-specific directories. Optionally, tiles without sufficient tree-species-patch coverage or without intersecting tree-species were exported as unlabelled samples for downstream evaluation tasks.

For each extracted tile, geospatial metadata were recorded, including source orthomosaic identifier, pixel resolution, and geographic bounding box derived from the raster transform. All metadata were aggregated into a GeoJSON file, enabling direct visualisation and spatial querying in GIS software.

To improve I/O efficiency, raster data were processed using block-wise reads aligned with the internal tiling structure of the GeoTIFF files, and image export was parallelised using a multi-threaded writer.

#### Image Classification Analysis: Model Training and Evaluation

The extracted image patches and associated metadata were used to train supervised image classification models (see Technical Validation section for comparison of different architectures) for canopy species identification (Figure 6). Labelled samples were organised into class-specific directories and loaded using a standard image dataset interface.

**Figure 6:**
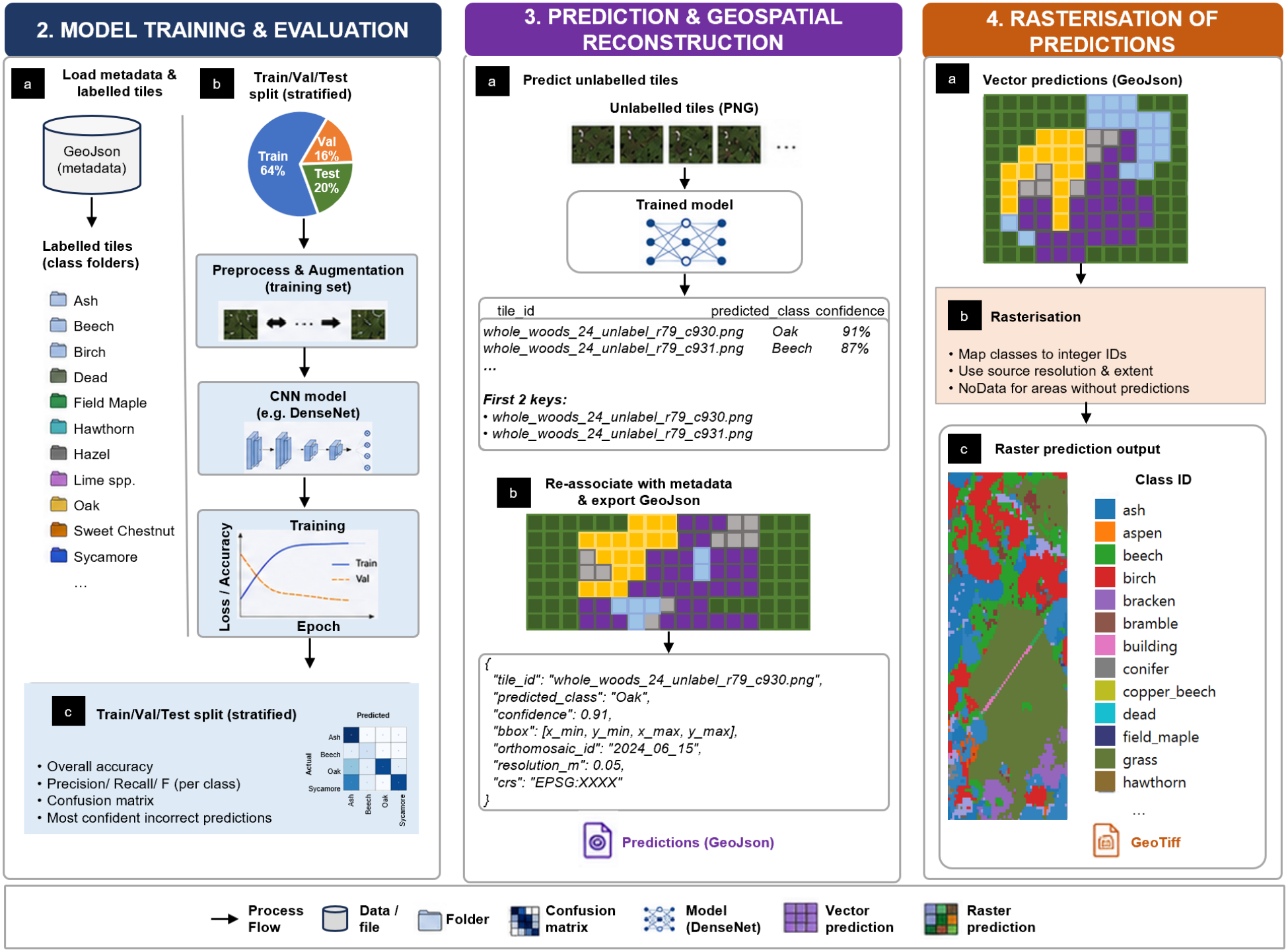
Workflow for Tree-Species classification from UAV orthomosaic imagery, including loading metadata GeoJSON, DenseNet training and evaluation, prediction of unlabelled tiles, geospatial reconstruction, and export of vector and raster prediction outputs.

Prior to training, all unlabelled samples were excluded from the supervised learning dataset. The remaining labelled dataset was partitioned into training (64%), validation (16%), and test (20%) subsets using stratified sampling to preserve class distributions across splits.

Input images were resized and normalised prior to model ingestion, with optional data augmentation applied to the training set. A range of convolutional neural network architectures were evaluated. Models were trained using a cross-entropy loss function and optimised with the Adam optimiser. Training was performed on GPU where available. Model performance was monitored on the validation set during training, and final evaluation was conducted on the held-out test set.

Performance metrics included overall accuracy as well as class-wise precision, recall, and F1-score. Confusion matrices were generated to assess inter-class misclassification patterns.

#### Prediction and Geospatial Reconstruction

Following model training, predictions were generated for unlabelled image tiles. Class probabilities were obtained via softmax normalisation of model outputs, and the most probable class was assigned to each tile along with an associated confidence score.

Predicted labels were subsequently re-associated with their corresponding spatial geometries using the previously generated metadata. This enabled reconstruction of spatially explicit prediction layers, which were exported as GeoJSON files containing predicted class, confidence score, and geographic footprint for each tile. These georeferenced outputs facilitate direct integration with GIS platforms for visualisation and further spatial analysis.

#### Rasterisation of Prediction Outputs

To facilitate spatial analysis and integration with raster-based workflows, vector prediction outputs were converted to raster format. Predicted class labels were first mapped to integer identifiers to enable consistent encoding across the dataset. The resulting vector layer was then rasterised using the spatial extent of the prediction geometries and a fixed pixel resolution matching the native spatial resolution of the source orthomosaic.

The rasterisation process assigned each pixel the class identifier of the corresponding vector feature, with NoData values used for areas without predictions. The resulting raster outputs provide a continuous spatial representation of model predictions and can be directly visualised or analysed within standard GIS environments.

#### Spatial Post-Processing

In addition to the raw prediction maps, we also produced an additional set of maps that incorporated some simple post processing with an aim to reducing noise in the predictions. When examining the raw maps, we identified instances where single tiles of a given tree species class were surrounded by tiles of different classes (e.g. single oak tile surrounded by other species). Such instances are highly unlikely to be correct predictions, given that the tiles are c. 1.49×1.49m in size and therefore much smaller than an individual tree crown. We quantified class-specific patch sizes by grouping adjacent tiles of the same class into spatial components based on shared edges, exploiting the regular grid structure of the tiled dataset. For each class, small, isolated components, below a predefined size threshold, were identified and treated as likely misclassifications. These thresholds were chosen based on species-specific crown sizes taken from the crown-level delimited ground data. Crown areas were computed in square metres using a projected coordinate reference system to ensure metric accuracy. Small artefacts were removed using a minimum area filter prior to analysis. For each species, summary statistics of tree-species-patch area distributions were calculated, including percentiles, mean, standard deviation, and range. These statistics were then converted into equivalent tile counts based on the ground area represented by a single 128×128-pixel tile, using the native spatial resolution of the orthomosaic. Operational thresholds were defined using the lower tail of the tree-species-patch size distribution (5th percentile), expressed in tile units. The class-specific thresholds (smallest number of adjacent tiles allowed) were as follow: 4 (beech, oak, sweet chestnut), 3 (sycamore), 2 (ash, aspen, birch, conifer, copper beech, field maple, lime, poplar, willow). Understory, dead branches, ground-level vegetation and non-vegetation classes were not given a threshold. This approach aimed to provide conservative thresholds that retain small but valid crowns while filtering out spatially insignificant prediction artefacts.

Components smaller than the predefined threshold for each species, representing approximately 8% and 10% of all tiles in the 2024 and 2025 maps, respectively, were identified as potential classification noise. In post-processed Map A, these components were reassigned to the most common class among their immediately adjacent tiles, thereby reducing speckle effects while preserving complete spatial coverage. To produce the more conservative post-processed Map B, all tiles whose labels changed during this filtering procedure were identified through a raster comparison between the raw map and Map A in ArcGIS and reassigned to a new ”unclassified” category. This approach removes potentially unreliable predictions while explicitly identifying tiles affected by spatial filtering.

## Data Record

The data presented with this paper [45] are organised into three types: (1) Red-Green-Blue orthomoasics: whole study site high-resolution leaf-on orthomoasics for both 2024 and 2025; (2) Training and validation datasets: the data used to train, validate and test the CNN models; and (3) Canopy species classifier maps for 2024 and 2025.

### Orthomosaics

Full study site orthomosaics were produced for both 2024 and 2025 by stitching raw RGB images acquired using a UAV-mounted camera (see methods). They are provided in the form of raster files (GeoTIFF, CRS: EPSG:32630 - WGS 84 / UTM zone 30N) with a resolution of 1.168 cm per pixel.

### Training and Testing Dataset

The raw training and testing data consists of 2184 polygons (totalling 492,045m2), manually delimited and assigned to one of the 23 canopy species and land type classes (see methods and Figure 2). These polygons are provided as a single shapefile. We further provide a shapefile containing 1670 ground-truthed individual tree-species-patch polygons. While we did not explicitly use information on individual trees in this paper (rather amalgamating neighbouring crowns of the same species into class patches), we have provided these data as they may be of interest to researchers studying individual tree characteristics or training models aiming to detect individual tree crowns.

### Canopy Species Classifier Maps

Full study site canopy maps were produced for the two years (see Figure 7 for example). These were generated using the trained CNN model to predict the class of each of the unlabelled 1.49×1.49m tiles that make up the study site (1,779,441 and 1,776,427 for 2024 and 2025 respectively; note the tiles numbers differ due to slight differences in UAV flight areas). These predictions were then combined with the training and testing data tiles to create continuous classifier maps. We provide these maps in two formats: (1) GeoJSON files that include information on the model prediction class for each 128×128 pixel tile as well as confidence scores for these predictions, and (2) georeferenced raster files (GeoTIFF, CRS: EPSG:32630 - WGS 84 / UTM zone 30N) containing the predicted classes for each tile. For the GeoJSON files, each tile is recorded in with the following core properties: tile_id, centroid_x, centroid_y, epsg, gsd, source_file, crown_id (or null), species_label (or null), label_confidence, annotator_id, and qc_flag. This format preserves the mapping: *{*orthomosaic → crown polygon → tile*}*. We provide the raw prediction maps and the post-processed predictions (post-processed map A and B) for each year as separate rasters (see methods). The colour palette for the 24 classes that make up the canopy classifier maps was consistent across the different maps. Figure 7 shows the georeferenced raw classifier map for 2025.

**Figure 7:**
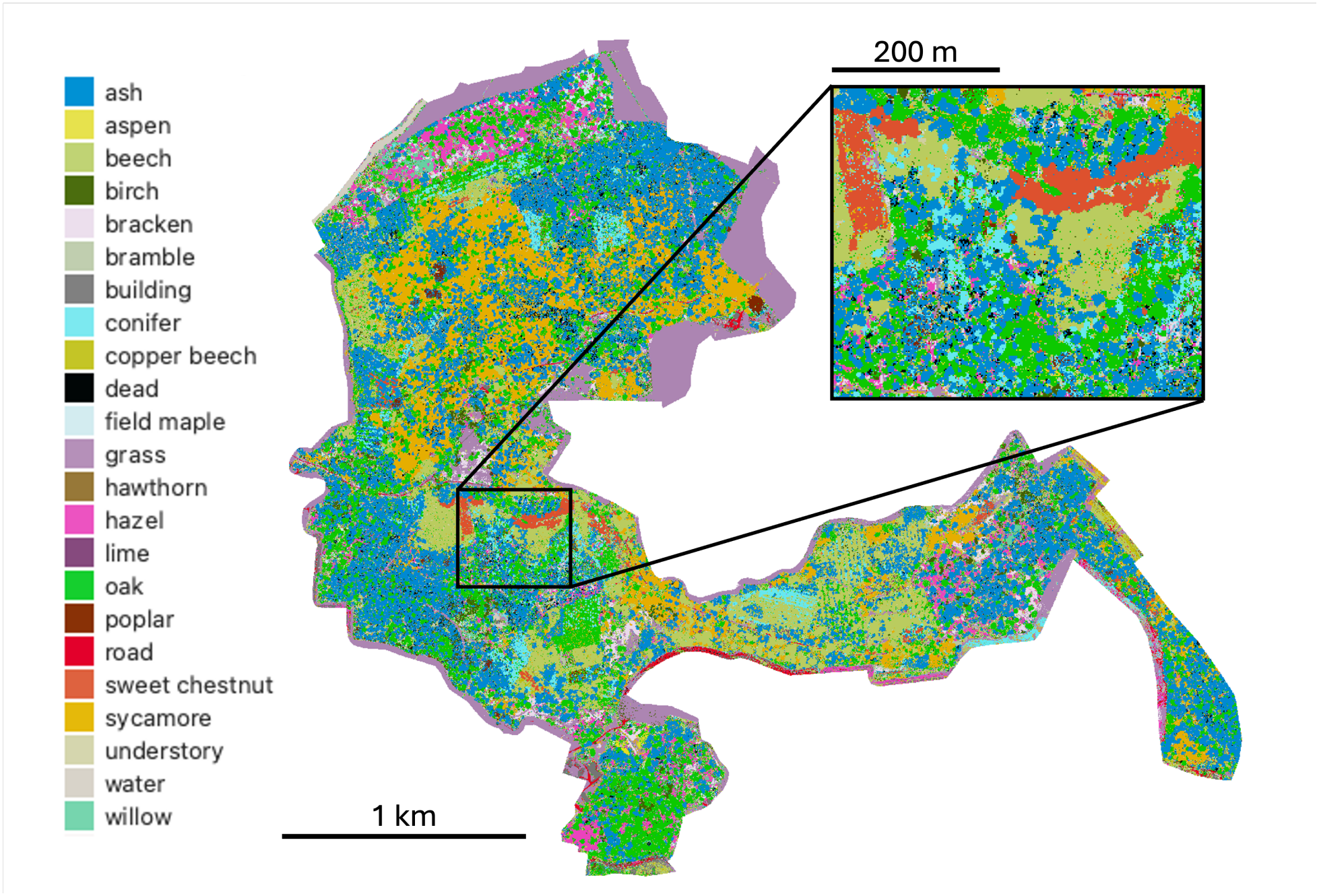
Predicted tree species and associated landscape feature map of Wytham Wood 2025, based on DenseNet model output. Tile size 1.49×1.49m.

## Technical Validation

The principal objective of this work was to produce a reliable forest-scale canopy species map. This technical validation section therefore focuses on: (1) justifying the core design choices, i.e. the choice of classifier architecture and tile size; (2) assessing the performance of the CNN model used to construct the map using the labelled test dataset, and (3) demonstrate the reliability of predictions applied to previously unlabelled areas by comparing independent predictions between two years and validating predictions against existing canopy data.

### Effect of Tile Size on Classification Performance

To determine the optimal spatial extent for tile-based classification, we evaluated four candidate tile sizes: 64×64, 128×128, 256×256, and 512×512-pixel size, using a ResNet-18 architecture trained and tested across five independent data-split runs for each tile size. This tile-size comparison was conducted using an earlier, smaller labelled dataset covering only a fraction of the study area (Figure 8), prior to full-dataset annotation, in order to identify the optimum tile size before scaling up data collection and model training.

**Figure 8:**
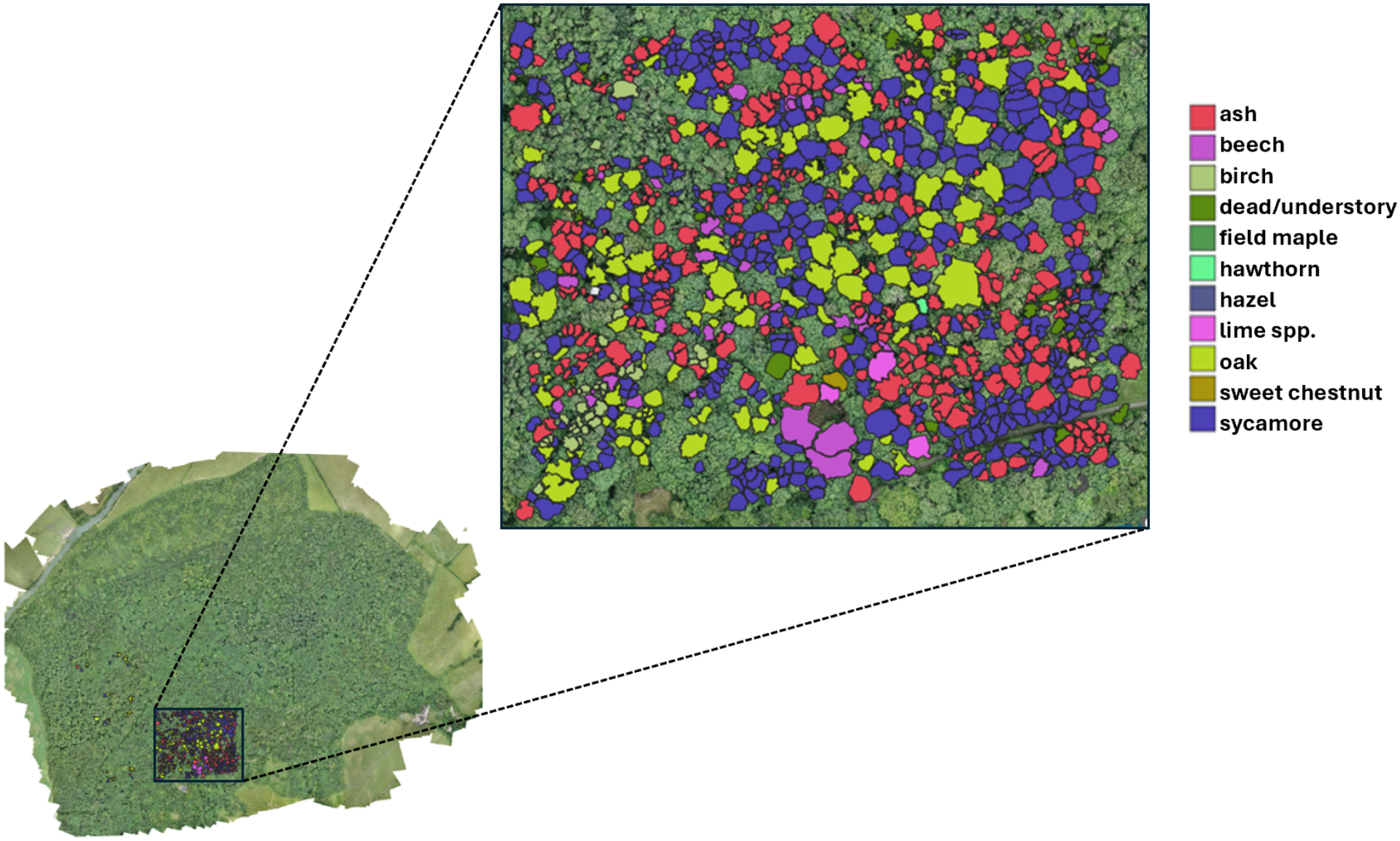
Preliminary labelled sample area used to extract and compare Tree-Crown tiles of different spatial extents prior to full-dataset annotation and model training.

Tile size directly determines how much of each annotated tree crown, and how much surrounding canopy context, is captured within a single classification unit (Figure 9). At 64×64-pixels, tiles frequently capture only a fraction of a single crown, providing limited contextual information for larger canopies. As tile size increased to 128×128 and 256×256-pixel size, tiles more fully enclosed individual crowns while still remaining largely crown-specific. At 512×512-pixel size, tiles routinely spanned multiple adjacent crowns of different species, introducing mixed-class pixels within a single training/prediction unit. Moreover,species with small tree crowns become under-represented at this tile size because they rarely comprise the majority of a tile.

**Figure 9:**
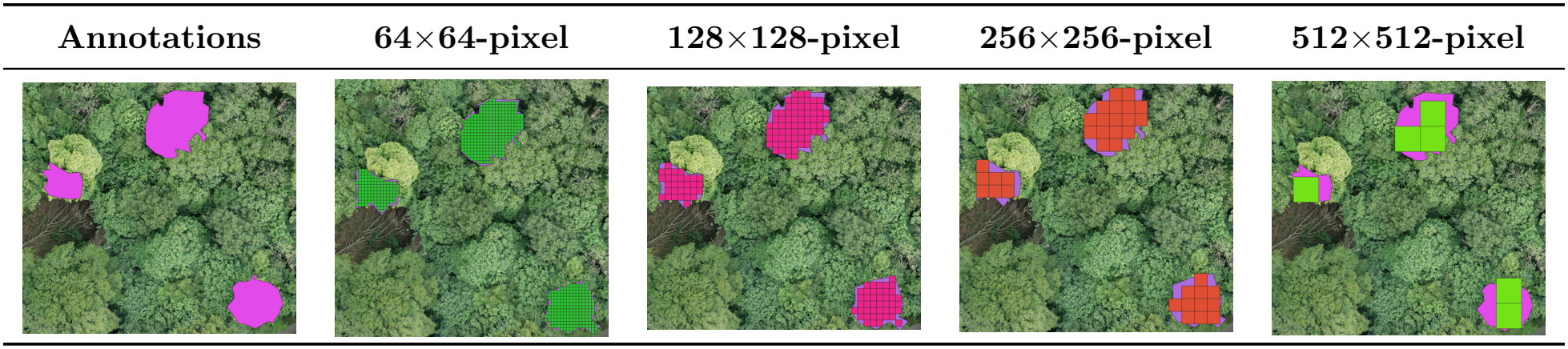
Spatial coverage of Tree-Crown tiles at different input sizes. The left panel shows the annotated tree crowns. The remaining panels illustrate the spatial coverage of 64×64-, 128×128-, 256×256-, and 512×512-pixel tiles generated around the same crowns. Smaller tiles preserve fine-scale canopy detail but may capture only part of an individual crown. Larger tiles progressively incorporate complete crowns, neighbouring vegetation, adjacent crowns, canopy gaps, and broader forest context. This comparison illustrates the trade-off between crown coverage and label purity used to guide tile-size selection.

Increasing tile size substantially reduced the number of tiles available per species within this preliminary dataset (Table 2), as tile area scales quadratically with tile dimension. At 64×64 pixels, the dataset comprised over 65,000 tiles across all species, whereas at 512×512 pixels this fell to only 234 tiles in total. This reduction disproportionately affected minority species: hazel and field maple, for example, were represented by zero tiles at the 512×512 scale, and birch and sweet chestnut by only a single tile each. Such small sample sizes make model performance highly sensitive to which examples happen to fall in the training versus test partition for a given random seed, compounding the mixed-species contamination described above and likely explaining both the reduced median accuracy and the substantially greater between-run variability observed at 512×512 pixels (Figure 10). Taken together, these findings indicated that 128×128-pixel tiles offered the best compromise for this preliminary dataset: large enough to enclose individual crowns, yet small enough to avoid the label contamination and crown-omission issues that emerged at coarser tile sizes. On this basis, 128×128-pixel tiles were adopted for full-scale annotation and model training across the complete study area.

**Table 2:** Number of tiles available per species at each tile size, Illustrating the reduction in sample size, particularly for minority species, as tile dimensions increase.

| **Species** | **64×64** | **128×128** | **256×256** | **512×512** |
|---|---|---|---|---|
| Ash | 17,305 | 3,725 | 618 | 48 |
| Beech | 3,224 | 717 | 136 | 15 |
| Birch | 1,169 | 239 | 38 | 1 |
| Dead/Understory | 1,568 | 323 | 44 | 3 |
| Field Maple | 18 | 4 | 1 | 0 |
| Hawthorn | 62 | 14 | 2 | 0 |
| Hazel | 2 | 0 | 0 | 0 |
| Lime spp. | 614 | 146 | 35 | 7 |
| Oak | 14,364 | 3,196 | 620 | 75 |
| Sweet Chestnut | 141 | 32 | 7 | 1 |
| Sycamore | 26,594 | 5,724 | 1,000 | 84 |
| **Total** | **65,061** | **14,120** | **2,501** | **234** |

**Figure 10:**
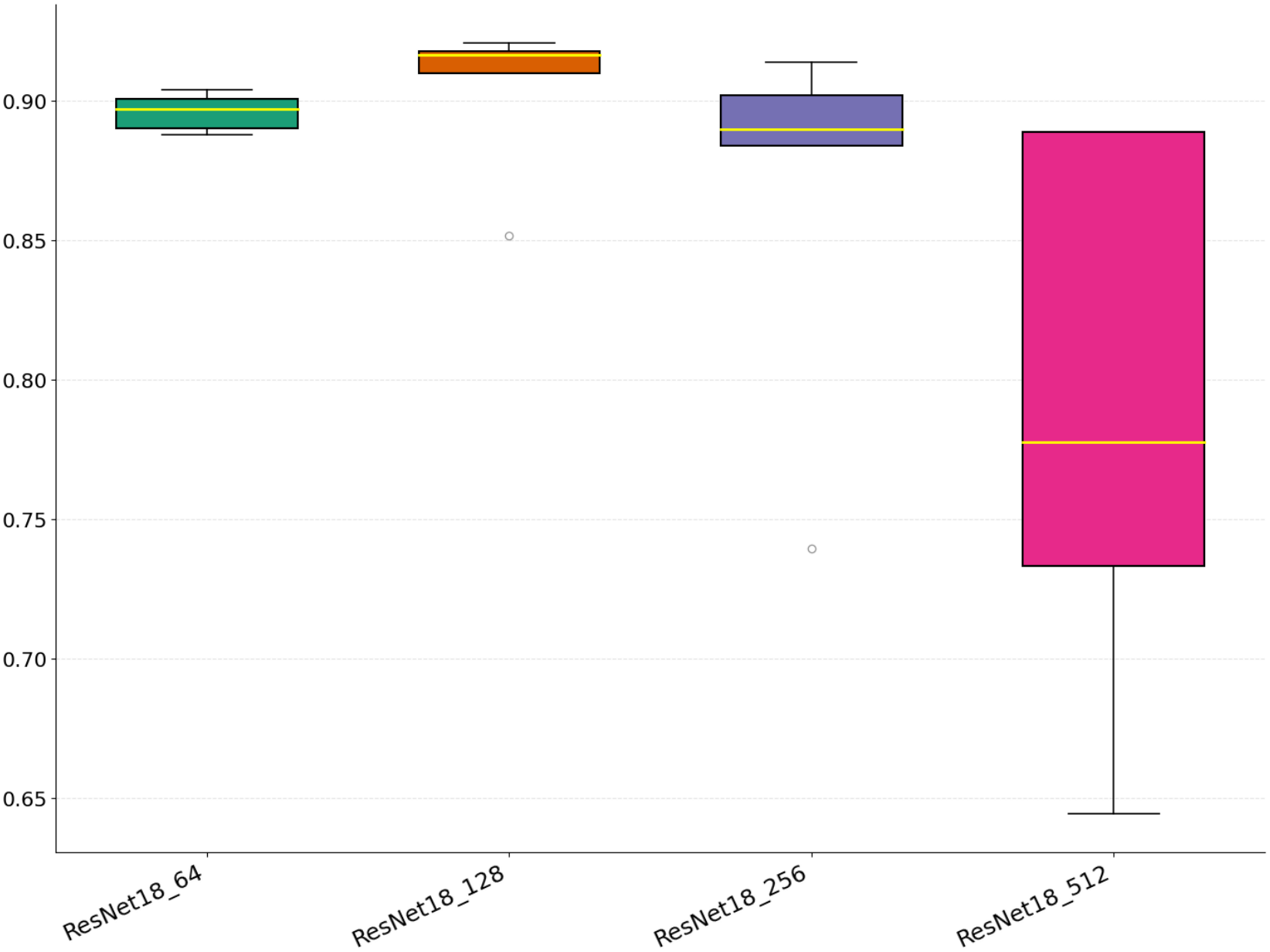
Effect of tile size on ResNet-18 classification accuracy. Distribution of test accuracy across five random data-split runs for ResNet-18 models trained using 64×64-, 128×128-, 256×256-, and 512×512-pixel tiles. Boxes represent the interquartile range, horizontal lines indicate the median, whiskers show the non-outlier range, and points denote outlier runs (notably in the 128×128 and 256×256 configurations). The 128×128-pixel configuration achieved the highest median accuracy and lowest between-run variability, whereas the 512×512-pixel configuration produced the lowest median and greatest variability.

This trade-off between crown coverage and label purity was reflected in classification performance (Figure 10). The 128×128-pixel size tiles achieved the highest median test accuracy (91.6%) and, aside from a single low-accuracy run (85.2%), the narrowest and most consistent spread across the five random seeds, indicating both superior and consistent performance. The 64×64-pixel tiles showed slightly lower but stable performance (median: 89.7%, range: 88.8–90.4%), while the 256×256-pixel tile size had a comparable median (89.0%) but greater variability, including one run with markedly reduced accuracy (73.9%). Performance degraded substantially at 512×512-pixel tiles, with the lowest median accuracy of any tile size (77.8%) and the widest overall spread (64.4–88.9%), reflecting inconsistent performance driven by multi-crown, mixed-species tiles at this scale.

On the basis of these results, we selected 128×128-pixel size as the tile size for all subsequent model comparisons (including the DenseNet architecture reported below) and final map production, as it provided the best balance between capturing sufficient within-crown detail and minimising label contamination from neighbouring tree crowns.

### Model Performance

The trained DenseNet model achieved an overall test accuracy of 98.4% across 23 classes (Table 3). However, the test set was strongly imbalanced: grass alone accounted for 17,333 of 34,476 test samples (50.3%), and the five most frequent classes (i.e. grass, beech, oak, sycamore, ash) together comprised 85.8% of all test samples. Because overall accuracy is a support weighted metric, it is dominated by these majority classes and does not reflect performance on rarer tree species. The macro-averaged F1-score across all 23 classes, which weights each class equally regardless of sample size, was substantially lower at 91.1%, indicating that a subset of minority classes performed considerably worse than the headline accuracy figure suggests.

**Table 3:** Per-class Precision, Recall, F1-Score, and Support for the DenseNet Tree-Species classification model on 2024 dataset.

| **Class** | **Precision (%)** | **Recall (%)** | **F1-Score (%)** | **Support** |
|---|---|---|---|---|
| Ash | 96.5 | 94.8 | 95.6 | 2150 |
| Aspen | 95.8 | 95.8 | 95.8 | 48 |
| Beech | 97.4 | 98.3 | 97.8 | 4099 |
| Birch | 96.8 | 95.6 | 96.2 | 545 |
| Bracken | 100 | 98.7 | 99.4 | 159 |
| Bramble | 97.3 | 98.6 | 97.9 | 73 |
| Building | 95.6 | 100 | 97.8 | 261 |
| Conifer | 96.7 | 97.7 | 97.2 | 607 |
| Copper_beech | 100 | 100 | 100 | 6 |
| Dead | 64.4 | 61.3 | 62.8 | 124 |
| Field_maple | 95.7 | 82.7 | 88.7 | 243 |
| Grass | 99.8 | 99.9 | 99.8 | 17333 |
| Hawthorn | 100 | 33.3 | 50.0 | 3 |
| Hazel | 98.3 | 98.8 | 98.5 | 1067 |
| Lime_sp. | 100 | 63.2 | 77.4 | 38 |
| Oak | 95.7 | 96.5 | 96.1 | 3063 |
| Poplar | 100 | 98.3 | 99.1 | 173 |
| Road | 100 | 82.4 | 90.4 | 188 |
| Sweet_chestnut | 100 | 100 | 100 | 103 |
| Sycamore | 98.2 | 98.4 | 98.3 | 2929 |
| Understory | 51.1 | 76.7 | 61.3 | 60 |
| Water | 99.9 | 99.9 | 99.9 | 999 |
| Willow_sp. | 98.9 | 92.7 | 95.7 | 205 |
| **Overall Accuracy (%)** |  | 98.4 |  |  |

Classes with substantial test-set support (support*>*500) were consistently well classified, with F1-scores between 96% and 100% for ash, beech, birch, conifer, hazel, oak, sycamore, and water. Building, grass, and sweet chestnut also achieved F1-scores *≥* 98%.

Performance was markedly weaker for a small number of classes, and the precision/recall split reveals two distinct failure modes rather than a single pattern of “poor performance”. First, dead trees (F1=62.8%, support=124) showed low precision (64.4%) and low recall (61.3%) despite moderate sample size, indicating genuine visual ambiguity: the confusion matrix (Figure 11) shows dead tree tiles are frequently predicted as ash (26%), consistent with overlapping colouration between senescent/defoliated crowns and ash canopy in RGB imagery. Many of the ash trees in Wytham are affected by the disease ash dieback, caused by the fungus *Hymenoschyphus fraxineus* [35]. This disease causes the canopy to thin, usually over a period of several years, resulting in a visual mix of ash canopy and dead branches at a very small spatial scale. This poses a challenge for the classifier model and explains the weak performance of the dead tree class and confusion with ash. Further confusion will have been introduced by the fact that some of the ash images on which the model was trained will have been suffering from dieback (see ash example tile in Figure 5). This ambiguity is illustrated in Figure 12, which shows model predictions over a standing dead tree: tiles overlapping bare branches are correctly classified as dead, while tiles at the crown margin, where neighbouring ash and sycamore canopy is visible within the same 128×128-pixel footprint, are instead classified as the neighbouring species. Because tiles are defined on a fixed spatial grid rather than aligned to species patch outlines, any tile spanning different species patches necessarily contain mixed-species pixel content, and the classifier’s prediction reflects whichever canopy is visually dominant within that tile. This tile-grid effect is a plausible contributor to reduced precision and recall for classes, such as dead trees, whose crowns are frequently adjacent to denser, more visually dominant neighbours. Second, several classes showed high precision but low recall, indicating the model under-predicts them in favour of a visually similar majority class rather than confusing them broadly: lime species (precision=100%, recall=63.2%) and field maple (precision=95.7%, recall=82.7%) were both principally confused with beech, and road (precision=100%, recall=82.4%) was confused with hawthorn. In these cases the model is conservative, it rarely mislabels other classes as lime species, field maple, or road, but frequently fails to recognise them when present.

**Figure 11:**
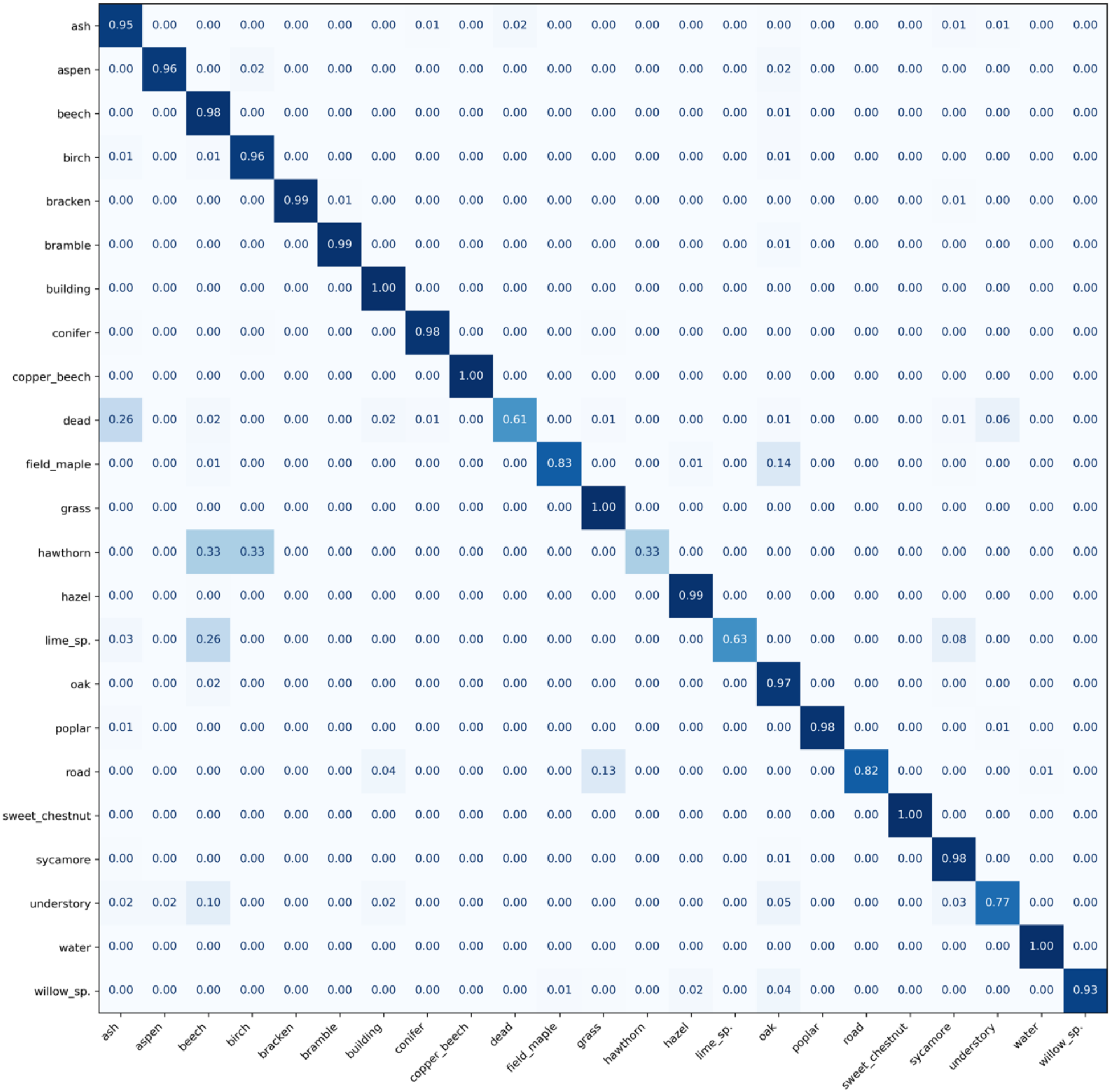
Confusion matrix for Tree-Species classification DenseNet model trained on the 2024 dataset.

**Figure 12:**
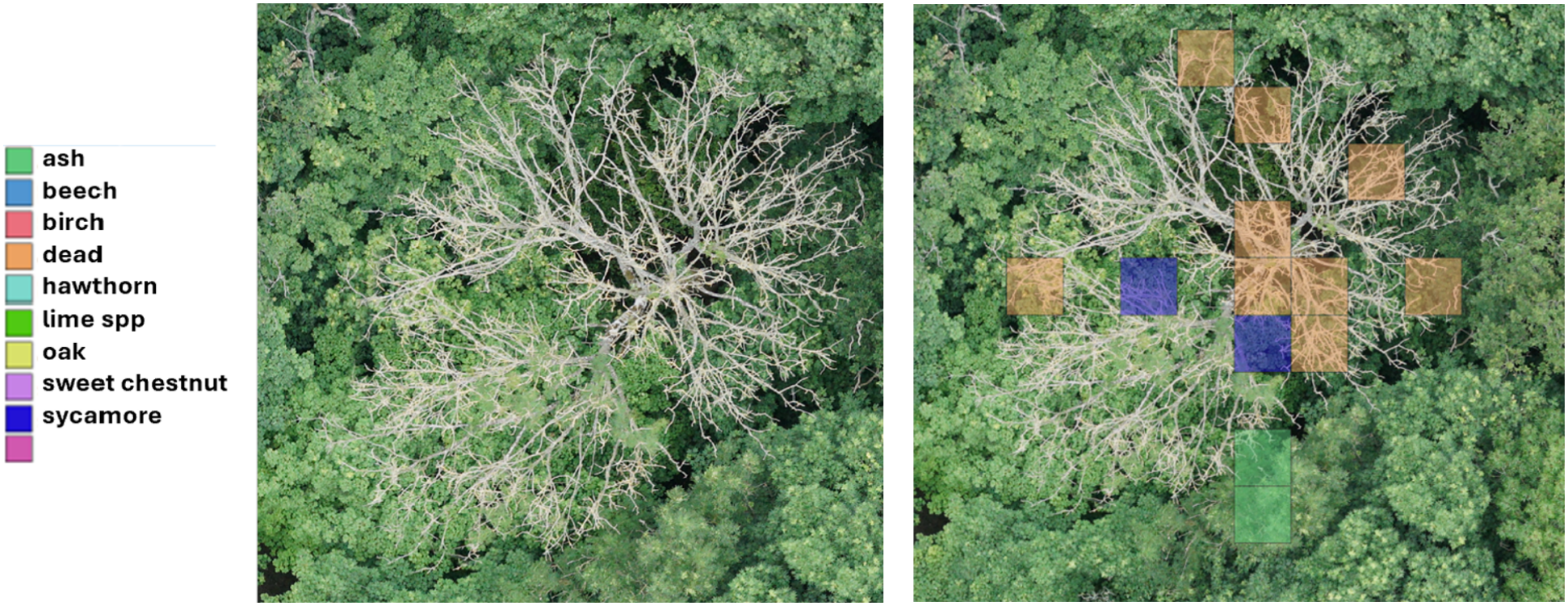
Example spatial predictions over a standing dead tree (left: unannotated orthomosaic crop for reference; right: predicted tile classifications). Tiles overlapping bare, leafless branches are correctly classified as dead (brown), while tiles at the crown margin are classified as sycamore (blue) and ash (green), reflecting the visually dominant canopy within each fixed 128×128 pixel tile. This illustrates how a regular tiling grid, rather than crown-aligned segmentation, can produce mixed predictions at canopy boundaries.Figure 12: Example spatial predictions over a standing dead tree (left: unannotated orthomosaic crop for reference; right: predicted tile classifications). Tiles overlapping bare, leafless branches are correctly classified as dead (brown), while tiles at the crown margin are classified as sycamore (blue) and ash (green), reflecting the visually dominant canopy within each fixed 128×128 pixel tile. This illustrates how a regular tiling grid, rather than crown-aligned segmentation, can produce mixed predictions at canopy boundaries.

Understory showed the opposite asymmetry: precision was low (51.1%) despite reasonable recall (76.7%, support=60), meaning the model frequently mislabelled tiles from other classes as understory rather than the reverse. This is consistent with understory functioning as a visual heterogeneous, catch-all ground vegetation category whose appearance overlaps with the shaded or partially occluded margins of multiple canopy classes.

Hawthorn returned the lowest F1-score (50%) but this reflects an extremely small test-set support of only three samples, one of which was misclassified; the corresponding precision of 100% (no other class was ever predicted as hawthorn) indicates this reflects sampling variance in an under represented class rather than a systematic classification failure. Copper beech and sweet chestnut likewise achieved perfect precision and recall, but with support of only 6 and 103 samples respectively; these figures should be interpreted with the same caution and are not necessarily indicative of performance at scale (although each species is distinctive in terms of leaf colour, and leaf shape, respectively). We report per-class support alongside precision, recall, and F1 in Table 3 specifically so that readers can weigh these metrics against sample size rather than treating all reported scores as equally reliable.

### Consistency of Classification Performance Across Acquisition Years

To assess whether classification performance was specific to a single acquisition, we compared per class precision, recall, and F1-score for models independently trained and evaluated on orthomosaics of the same site and the same underlying trees captured in 2024 (Table 3) and 2025 (Table 4). Both overall accuracy (98.4% in 2024 versus 97.5% in 2025) and macro-averaged F1-score (91.1% versus 90.3%) were slightly lower in 2025, but the two years showed a broadly consistent pattern of per class performance (Figure 13). In particular, the classes identified as weakest in the 2024 analysis remained weakest in 2025 at closely comparable magnitudes: dead trees (F1=62.8% in 2024, 62.3% in 2025), hawthorn (F1=50% in both years, from an identical support of three test samples), understory (F1=61.3% in 2024, 55.4% in 2025), and lime species (F1=77.4% in 2024, 78.3% in 2025). Per-class support was also near-identical between years (e.g. grass: 17,333 versus 16,820; hawthorn: 3 versus 3; copper beech: 6 versus 6), as expected given the shared site and tree population. This recurrence of the same weak classes at similar support and similar magnitude across two independently trained models and two independently captured orthomosaic files of the same trees indicates that the confusions discussed above (dead trees/ash overlap, hawthorn/copper-beech under-representation, understory as a heterogeneous catch-all class) reflect stable properties of the underlying classification problem and the trees themselves, rather than artefacts specific to a single year’s imagery or a single trained model.

**Table 4:**
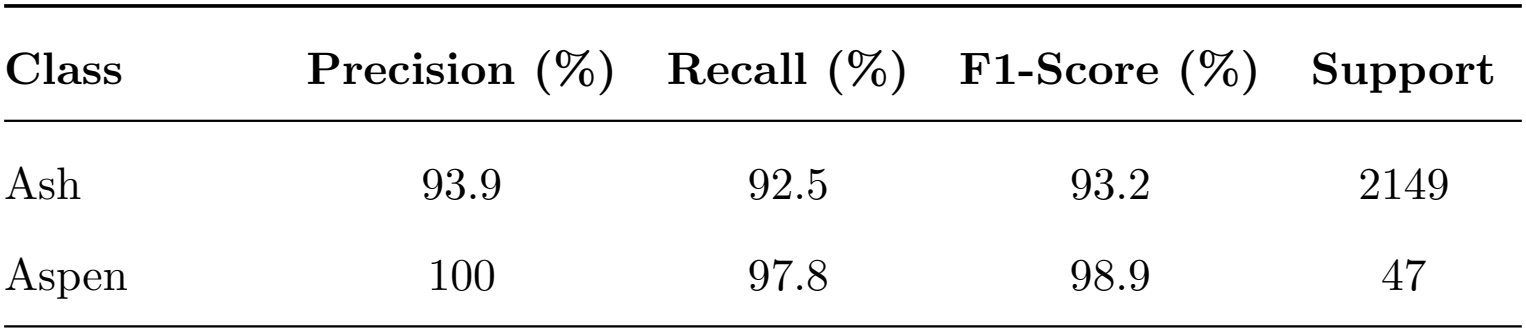
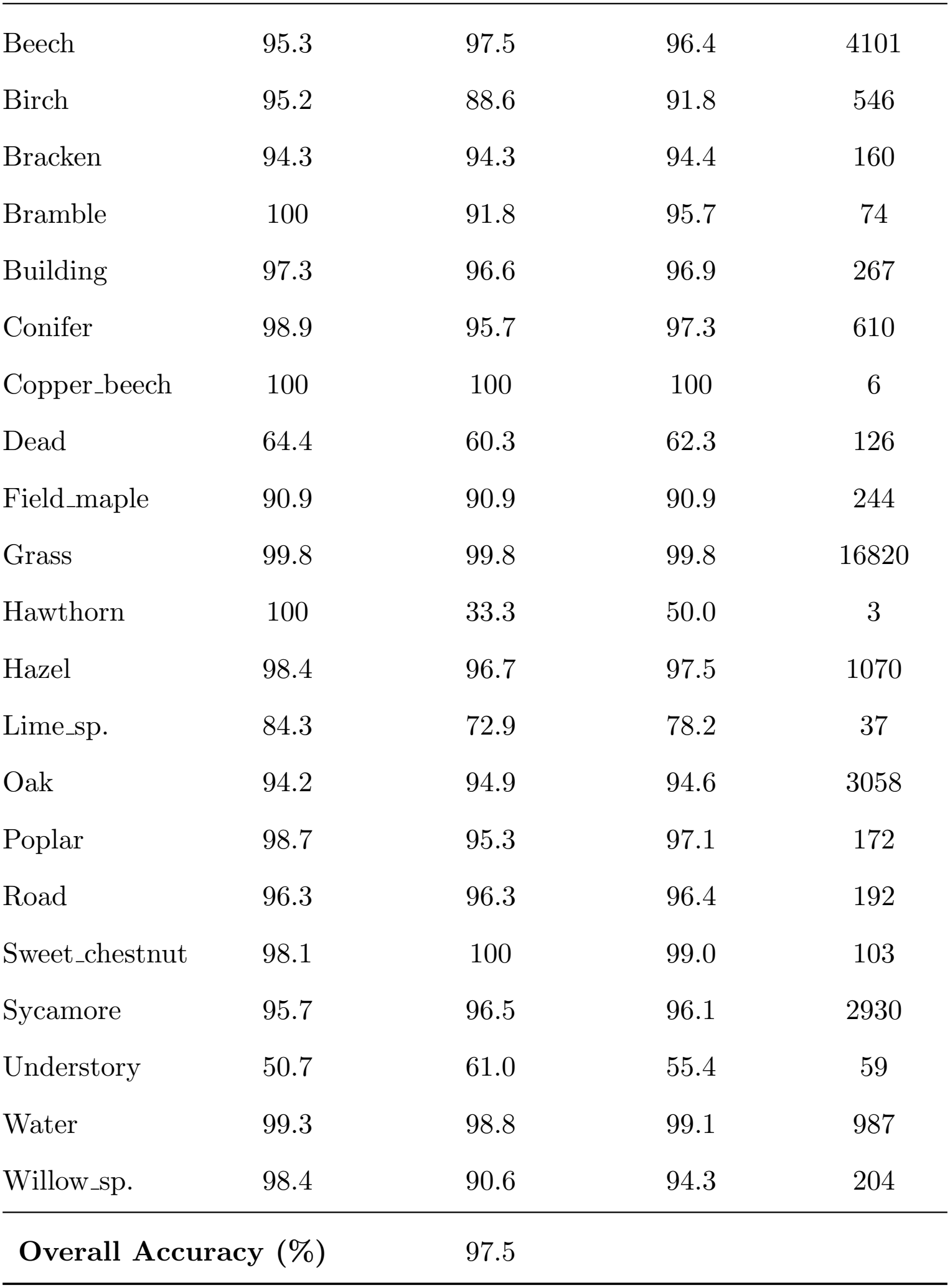
Per-class Precision, Recall, F1-Score, and Support for the DenseNet Tree-Species classification model on 2025 dataset.

| **Class** | **Precision (%)** | **Recall (%)** | **F1-Score (%)** | **Support** |
|---|---|---|---|---|
| Ash | 93.9 | 92.5 | 93.2 | 2149 |
| Aspen | 100 | 97.8 | 98.9 | 47 |
| Beech | 95.3 | 97.5 | 96.4 | 4101 |
| Birch | 95.2 | 88.6 | 91.8 | 546 |
| Bracken | 94.3 | 94.3 | 94.4 | 160 |
| Bramble | 100 | 91.8 | 95.7 | 74 |
| Building | 97.3 | 96.6 | 96.9 | 267 |
| Conifer | 98.9 | 95.7 | 97.3 | 610 |
| Copper_beech | 100 | 100 | 100 | 6 |
| Dead | 64.4 | 60.3 | 62.3 | 126 |
| Field_maple | 90.9 | 90.9 | 90.9 | 244 |
| Grass | 99.8 | 99.8 | 99.8 | 16820 |
| Hawthorn | 100 | 33.3 | 50.0 | 3 |
| Hazel | 98.4 | 96.7 | 97.5 | 1070 |
| Lime_sp. | 84.3 | 72.9 | 78.2 | 37 |
| Oak | 94.2 | 94.9 | 94.6 | 3058 |
| Poplar | 98.7 | 95.3 | 97.1 | 172 |
| Road | 96.3 | 96.3 | 96.4 | 192 |
| Sweet_chestnut | 98.1 | 100 | 99.0 | 103 |
| Sycamore | 95.7 | 96.5 | 96.1 | 2930 |
| Understory | 50.7 | 61.0 | 55.4 | 59 |
| Water | 99.3 | 98.8 | 99.1 | 987 |
| Willow_sp. | 98.4 | 90.6 | 94.3 | 204 |
| **Overall Accuracy (%)** |  | 97.5 |  |  |

**Figure 13:**
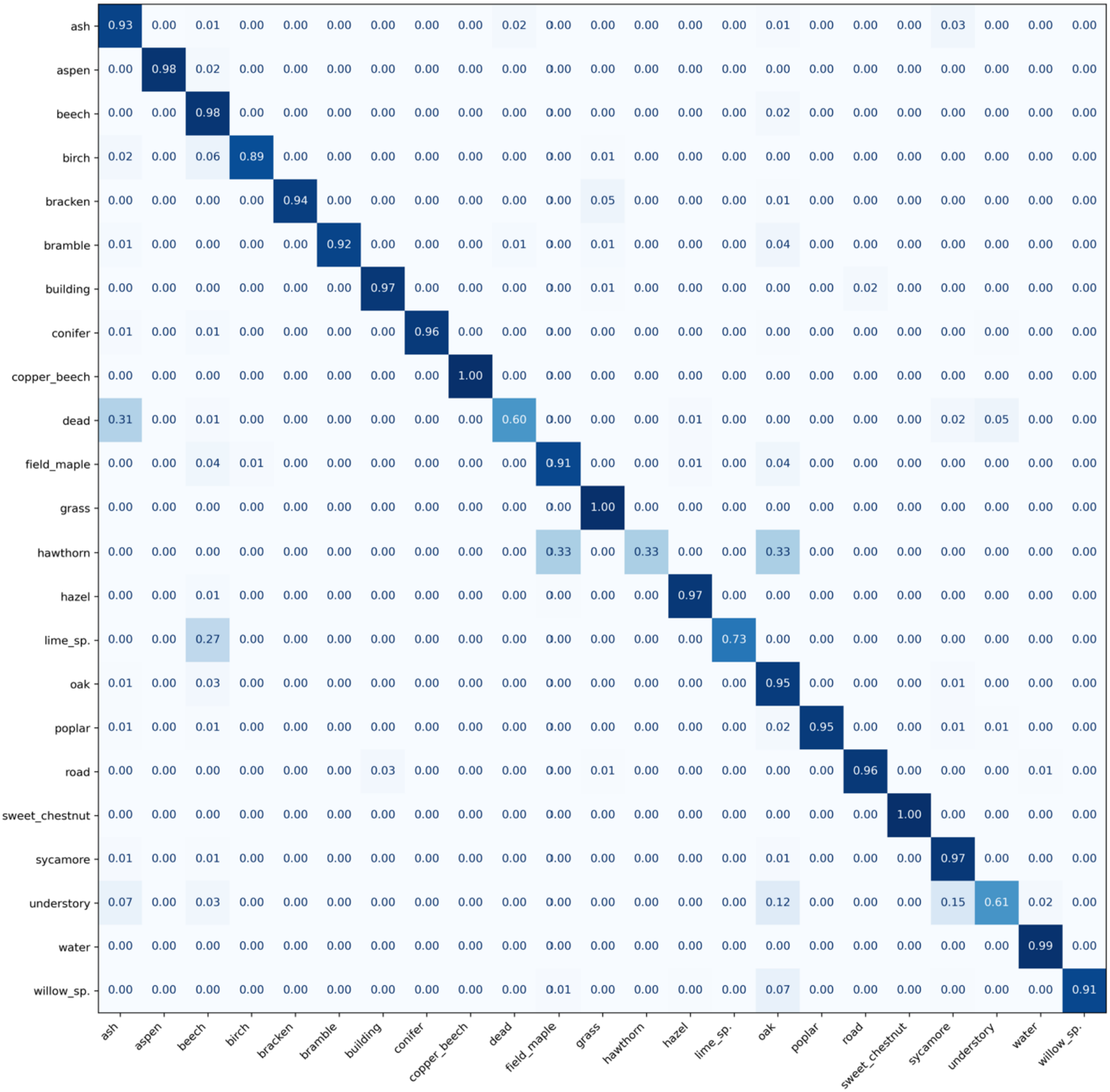
Confusion Matrix for Tree-Species Classification DenseNet Model Trained on the 2025 Dataset.

Not all classes were equally stable, however. Road improved substantially between years (F1=90.4% in 2024 to 96.4% in 2025), while bracken (F1=99.4% to 94.4%) and birch (F1=96.2% to 91.8%) declined more than the general year-on-year trend would suggest. Because the underlying trees were the same in both years, these shifts are more likely attributable to acquisition-specific factors, such as illumination, seasonal timing of capture, or flight conditions, than to changes in the classification task itself; confirming this would require comparing capture metadata (date, time, weather) across the two orthomosaic files rather than the classification outputs alone.

Noticeably, similar to the 2024 confusion matrix (Figure 11), the 2025 confusion matrix (Figure 13) shows dead tree tiles are frequently predicted as ash (26% in 2024 to 31% in 2025), consistent with overlapping colouration between senescent/defoliated crowns and ash canopy in RGB imagery.

### Qualitative Analysis of High-Confidence Misclassifications

Visual inspection (Figure 14) of the 36 highest-confidence incorrect predictions from each year showed that many errors occurred in tiles where the assigned class did not clearly correspond to the visually dominant image content. In the 2024 imagery, several tiles labelled as road contained substantial vegetation, shadow, gravel, or built surfaces and were predicted as grass or building. Tiles labelled as dead often contained only partial coverage by leafless branches, while neighbouring live canopy occupied much of the tile and was predicted as ash. Broadleaf-species errors in both years frequently occurred at species patch boundaries or in tiles containing multiple foliage textures, exposed branches, canopy gaps, or overlapping crowns.

**Figure 14:**
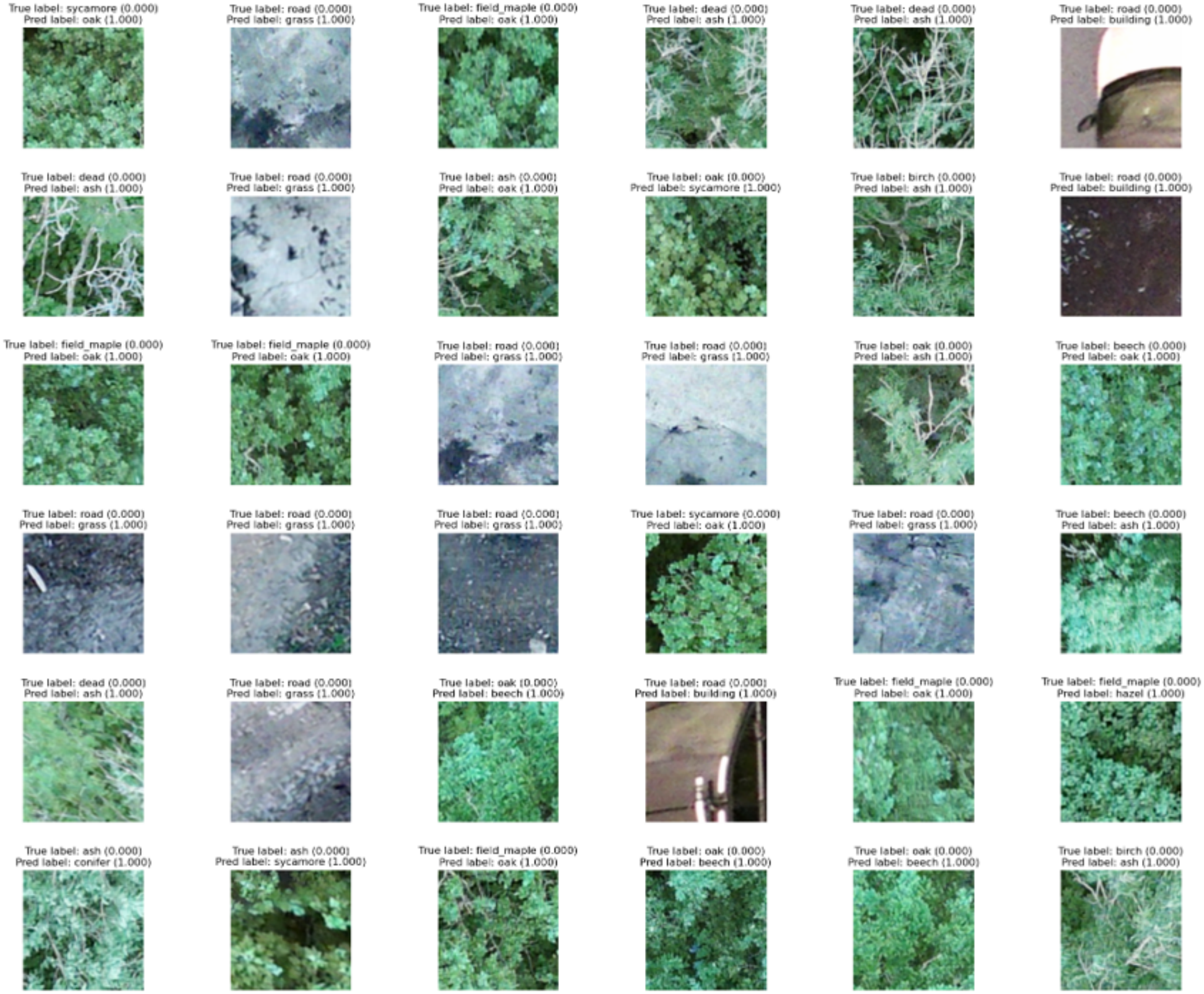
Most confident incorrect predictions for Tree-Species classification DenseNet model trained on the 2024 dataset.

The 2025 high-confidence errors (Figure 15) were dominated by reciprocal confusion among ash, oak, sycamore, beech, and birch. Many of these tiles showed similar dense green canopy texture at the selected spatial resolution and lacked a clearly isolated crown or distinctive species-level feature. Together, these examples suggest that some recorded misclassifications arose from spatially mixed tile content or weak correspondence between a single assigned label and the dominant visible features, rather than from errors on visually homogeneous examples of the labelled class. Because the examples were selected from the highest-confidence errors, they are illustrative and should not be interpreted as representative of the frequency of each failure mechanism across the complete test set.

**Figure 15:**
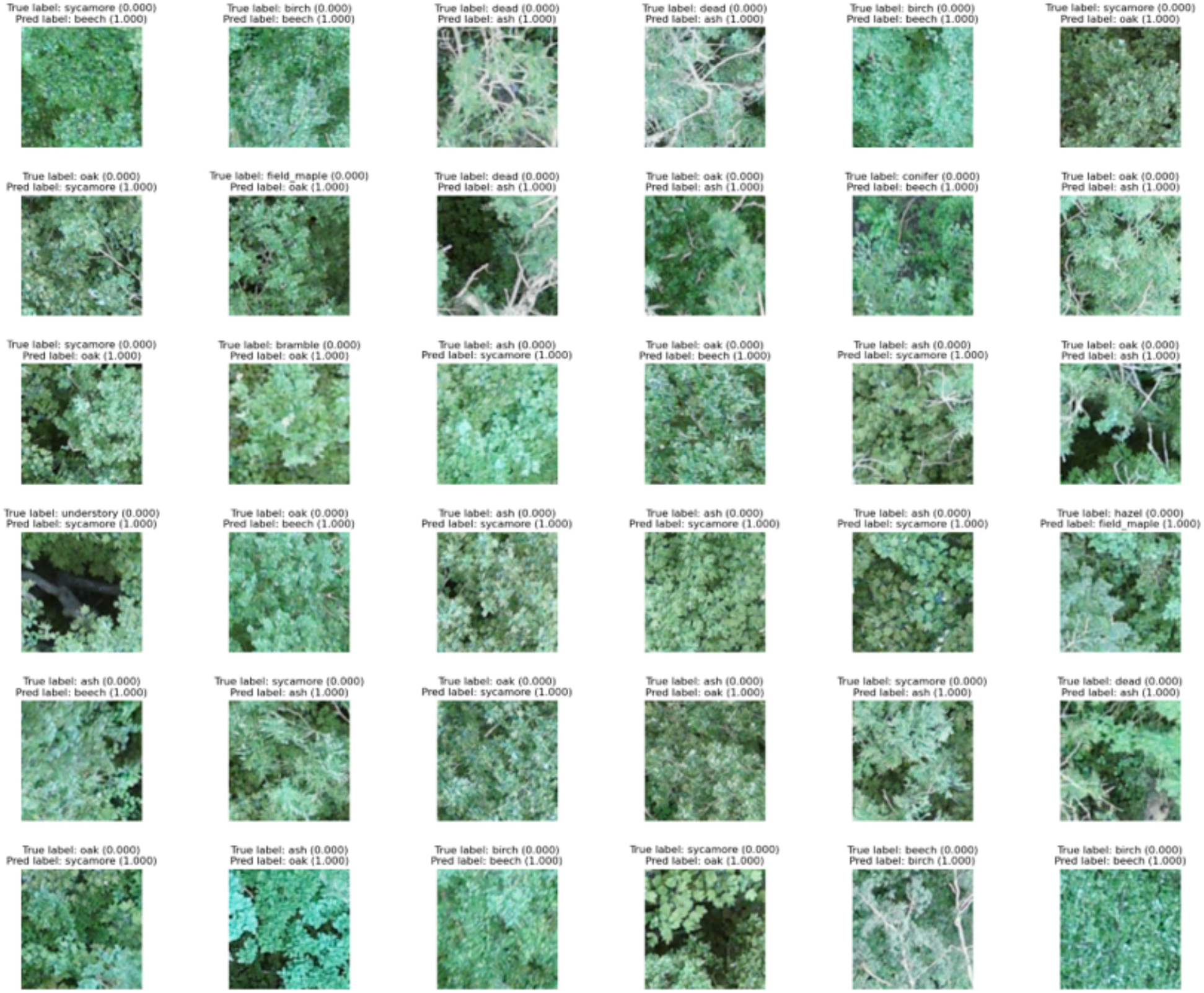
Most confident incorrect predictions for Tree-Species classification DenseNet model trained on the 2025 dataset.

To assess temporal consistency in species-level classification performance, we compared per-class F1-scores between the 2024 and 2025 orthomosaic datasets (Figure 16a). F1-scores for the two years were tightly clustered around the y=x line, and the resulting Pearson correlation was extremely high (*r* = 0.9844, *p* = 2.46 × 10*^−^*^17^), indicating that species which were easy to classify in 2024 remained easy in 2025, and species that were challenging remained consistently challenging. Complementing this, the per-species change in F1-score (ΔF1 = F1_2025_ *−* F1_2024_) was small for most classes (typically within *±*2 percentage points), with larger shifts confined to low-support or structurally heterogeneous classes such as understory, birch, and bracken (Figure 16b). Importantly, no species exhibited large or systematic degradation, and the overall pattern of ΔF1 values is consistent with the very high temporal correlation. Together, these results demonstrate that the dataset provides reliable, year-to-year species-level classification performance, supporting its suitability for longitudinal ecological monitoring, benchmarking of tree species classification models, and downstream analyses requiring consistent class behaviour across time.

**Figure 16:**
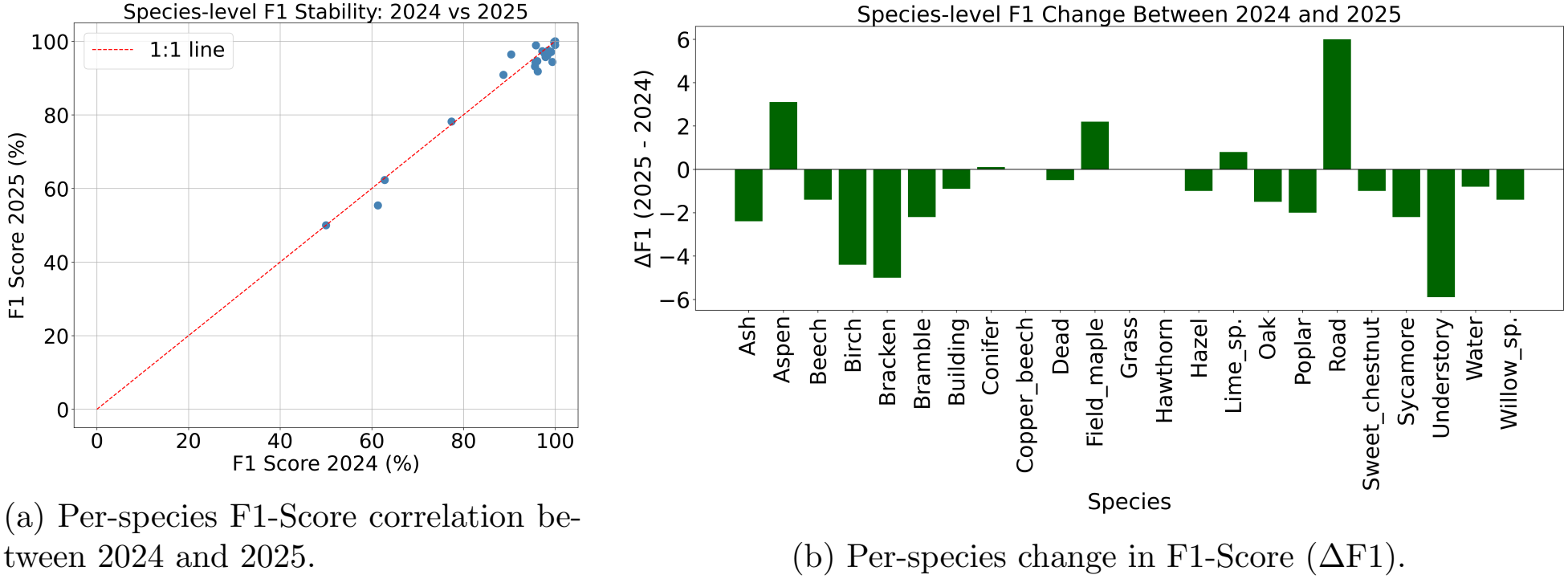
Temporal stability of species-level classification performance across acquisition years.

### State Of The Art (SOTA) Comparison

To contextualise the choice of DenseNet-161 [46] as the backbone for dataset generation, we benchmarked the model against a set of representative state-of-the-art architectures spanning the major families of modern visual feature extractors (Figure 17). ResNet-101 [47] provides a widely recognised deep convolutional baseline and serves as a canonical reference point in supervised image classification. DenseNet-161 represents the dense-connectivity CNN family and is included both as a baseline and as the candidate backbone under evaluation. ConvNeXt-Tiny [48] offers a contemporary convolutional architecture incorporating design principles inspired by transformer models, and is now regarded as a strong supervised baseline. Finally, ViT-Small/16 [49] introduces a capacity-aligned transformer model, enabling comparison between convolutional and attention-based approaches. Together, these models cover classic CNNs, dense-connectivity networks, modern ConvNets, and lightweight transformers, providing a balanced and coherent basis for assessing the suitability of DenseNet-161 for large-scale dataset construction.

**Figure 17:**
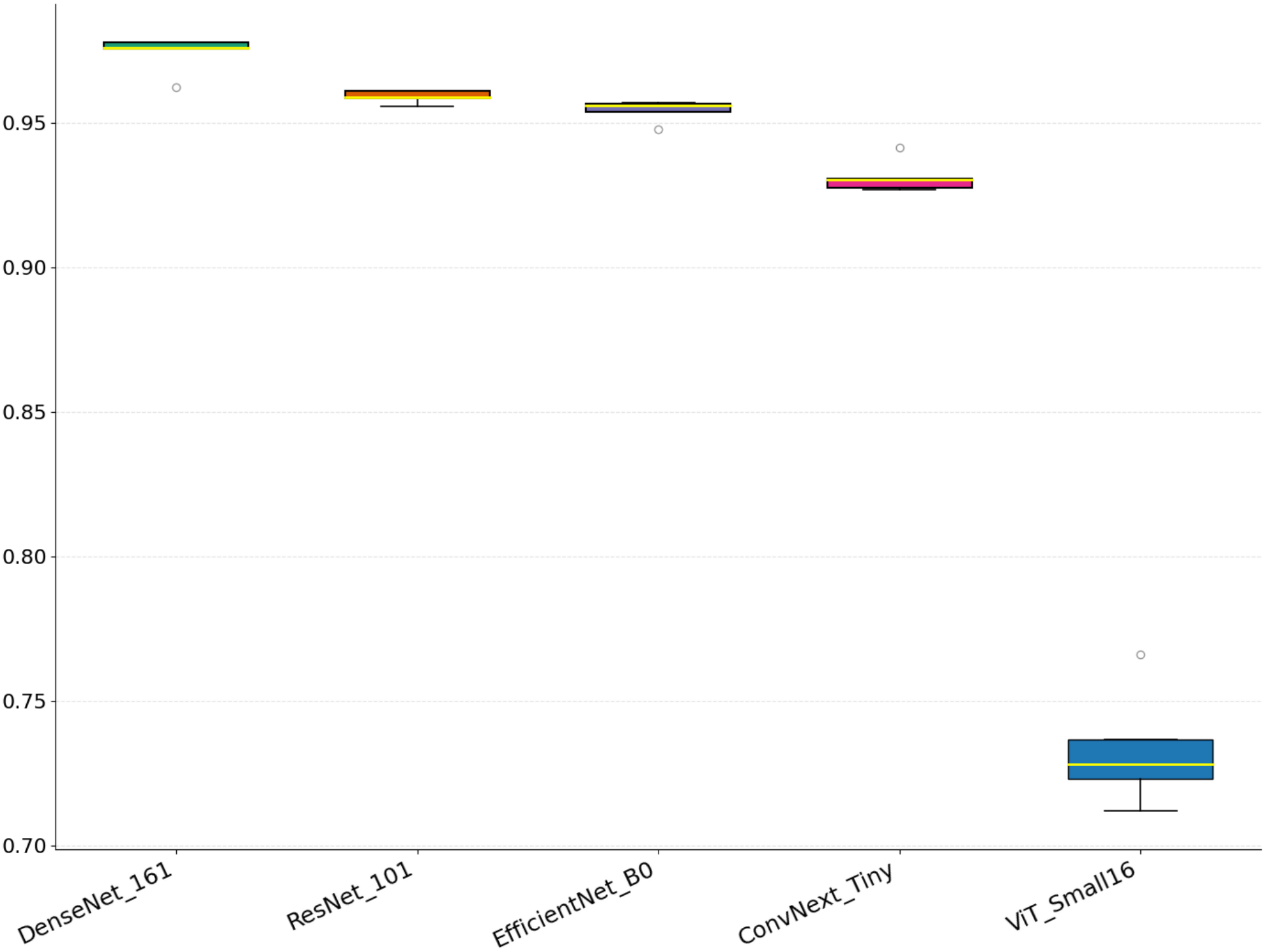
Performance comparison across baseline architectures. Boxplots show the distribution of classification accuracy obtained for DenseNet-161, ResNet-101, EfficientNet-B0, ConvNeXt-Tiny and ViT-Small/16 across all experimental runs. DenseNet-161 exhibits the highest median performance and lowest variability, supporting its selection as the backbone model for dataset generation.

The comparative boxplots highlight clear differences in performance across the five baseline architectures. DenseNet-161 achieves the highest median accuracy and exhibits minimal variability across runs, indicating both strong predictive performance and stability. ResNet-101, EfficientNet-B0 and ConvNeXt-Tiny form a second tier of models with broadly similar median values, though each displays wider dispersion than DenseNet-161, suggesting greater sensitivity to training conditions. In contrast, ViT-Small/16 performs substantially worse, with a markedly lower median and pronounced variability, reflecting the challenges faced by transformer models when trained from scratch on datasets of this scale. Overall, the figure demonstrates that DenseNet-161 provides the most reliable and consistently high performance among the evaluated architectures, supporting its selection as the backbone for dataset generation.

### Comparison of Model Predictions Between Years

We trained and tested our CNN model on two independent datasets for our study site, collected in consecutive summers (2024 and 2025), which allowed us to assess the consistency of model predictions by comparing the outputs from these two years. For these analyses, we clipped the post-processed B maps (see methods) to exclude tiles outside of the woodland (e.g. pasture and crop fields). The 2024 orthomoasic for one of the five flight areas (Bean Wood, 25 ha) appeared noticeably washed out, possibly due to light conditions during the flight or issues with image calibration during image processing. Visual inspection of the model predictions for this area revealed multiple spurious predictions (e.g. a significant amount of ash and birch was incorrectly predicted as aspen). We therefore excluded this area of the woodland from analyses comparing predictions between years (although analysis using the whole dataset yielded broadly similar results).

At the woodland scale, there was strong agreement in class composition (see Table 5), with canopy species differing by less than 1% between years, except for ash (1.64%) and oak (1.14%). We then compared the agreement in the model predictions for each class at variable spatial scales. We divided the woodland into hectare squares (N=281 that fell completely within the woodland), and sub-divided these into 50×50m (N=1,124), 25×25m (N=4,495) and 12.5×12.5m (N=17,963) squares, and calculated the correlation between the amount of a class in each grid square in 2024 and 2025. The agreement in model predictions between years remains high even at small spatial scales for all canopy classes, with the exception of aspen and lime, which comprise only a tiny amount of the woodland (*<* 0.1%, see Figure 5).

**Table 5:** Comparison of the post-processed species classifier output from 2024 and 2025. Classes are ordered based on the amount of total area in the 2024 dataset (i.e. most to least common class) and split into canopy species, non-canopy vegetation classes, non-vegetation classes, and unclassified. The first two columns show the relative contributions of each class in 2024 and 2025 (percent) and the third column gives the difference. The last four columns show the Pearsons correlation coefficients for the relationships between the amount of a class that makes up a given grid square size (100×100 m - 12.5×12.5 m) in the two years.

| **Class** | **Map Composition 2024 (%)** | **Map Composition 2025 (%)** | **Difference (%)** | **100 m** | **50 m** | **25 m** | **12.5 m** |
|---|---|---|---|---|---|---|---|
| Ash | 30.4 | 32.0 | 1.64 | 0.99 | 0.99 | 0.98 | 0.97 |
| Oak | 15.1 | 13.9 | -1.14 | 0.96 | 0.96 | 0.95 | 0.93 |
| Sycamore | 13.5 | 13.5 | 0.01 | > 0.99 | > 0.99 | 0.99 | 0.98 |
| Beech | 11.1 | 11.3 | 0.27 | 0.98 | 0.97 | 0.96 | 0.93 |
| Hazel | 3.2 | 3.7 | 0.56 | 0.95 | 0.93 | 0.91 | 0.89 |
| Conifer | 2.8 | 2.7 | -0.10 | 0.96 | 0.96 | 0.94 | 0.92 |
| Birch | 1.3 | 1.6 | 0.36 | 0.93 | 0.91 | 0.89 | 0.87 |
| Sweet chestnut | 1.0 | 1.2 | 0.16 | 0.96 | 0.95 | 0.93 | 0.92 |
| Willow | 0.5 | 0.6 | 0.13 | 0.94 | 0.91 | 0.84 | 0.79 |
| Field maple | < 1 | 0.5 | 0.06 | 0.90 | 0.86 | 0.84 | 0.81 |
| Poplar | < 1 | < 1 | 0.12 | 0.90 | 0.85 | 0.85 | 0.78 |
| Copper beech | < 1 | < 1 | -0.05 | 0.97 | 0.96 | 0.94 | 0.91 |
| Aspen | < 0.1 | < 0.1 | -0.04 | < 0.01 | < 0.01 | 0.00 | < 0.01 |
| Lime | < 0.1 | < 0.1 | 0.06 | 0.51 | 0.49 | 0.29 | 0.23 |
| Understory | 5.0 | 1.5 | -3.53 | 0.68 | 0.63 | 0.60 | 0.57 |
| Grass | 3.0 | 2.8 | -0.18 | 0.96 | 0.94 | 0.94 | 0.90 |
| Dead | 1.7 | 1.5 | -0.26 | 0.90 | 0.88 | 0.86 | 0.82 |
| Bracken | 1.2 | 1.4 | 0.24 | 0.94 | 0.91 | 0.75 | 0.67 |
| Bramble | 0.7 | 0.7 | 0.01 | 0.77 | 0.78 | 0.75 | 0.67 |
| Hawthorn | < 0.01 | < 0.01 | 0.00 | 0.26 | 0.19 | 0.08 | 0.09 |
| Building | < 1 | < 0.1 | -0.30 | 0.44 | 0.39 | 0.42 | 0.42 |
| Water | < 0.1 | < 1 | 0.41 | 0.61 | 0.55 | 0.55 | 0.43 |
| Road | < 0.1 | < 1 | 0.17 | 0.79 | 0.75 | 0.68 | 0.59 |
| Unclassified | 8.3 | 9.7 | 1.42 | 0.83 | 0.78 | 0.69 | 0.57 |

Finally, we assessed the extent to which the predictions at the individual tile level (1.49×1.49m) were consistent between years. This was done by generating a change raster that identifies where tiles change classes between the 2024 and 2025 prediction raster files, using QGIS version 3.40.5 (QGIS Development Team, Open Source Geospatial Foundation). Comparison at this level revealed that 67% of tiles had the same predicted class between years. Visual inspection of the difference raster showed that tiles that were not consistent between years were more common on the boundaries between class types and therefore may be the result of genuine subtle differences between years in the positions of tree edges and/or small differences in the spatial referencing of the orthomosaics between years. Further inspection revealed that some areas of difference were the result of genuine change between years such as tree felling (e.g. due to ash dieback disease, *Hymenoscyphus fraxineus*), or grass growth on paths. Furthermore, some differences could be attributed to variation in light conditions leading to better predictions of some of the minority classes in one of the years.

Finally, some areas of difference were likely due to small patches of tiles not representing the same area of space across years, due to image stitching. Despite these instances of mismatch, two thirds of tiles showed agreement between years, demonstrating a high level of matching even at this very fine-grained sampling scale (1.49×1.49m) of a dynamic environment with multiple potential sources of error.

### Validating Predictions Against Existing Canopy Dataset

We compared the post-processed predictions from the 2025 canopy map with plot-level habitat data, collected as part of a long-term study of vegetation change at the study site [43]. The Dawkins plots are 164 permanent 10×10 m vegetation plots, distributed on a regular grid across Wytham Woods, excluding the southernmost and eastern section of the study site (see Figure 18(a)). The trees and shrubs within these plots are monitored at c. 10-year intervals. Here we make use of tree species presence/absence data from the 2023 survey, measured both as stem presence within the plot and presence in the canopy (*>* 2.5m high), measured along the SW-NE diagonal of the plot (see Kirby et al. [43] for further details). The accuracy of the existing positional data for these plots (c. 10m accuracy, measured using handheld GPS) was not sufficient to align the plots with our canopy prediction map. We therefore collected more accurate locations for a sample of 36 plots distributed across the site (see Figure 18(a)) by averaging GPS measure taken with an Emlid Reach RS2+ base station over a minimum of 15 minutes (resulting in c. 1-2m accuracy). These plots were chosen so that they did not contain any training/testing data.

**Figure 18:**
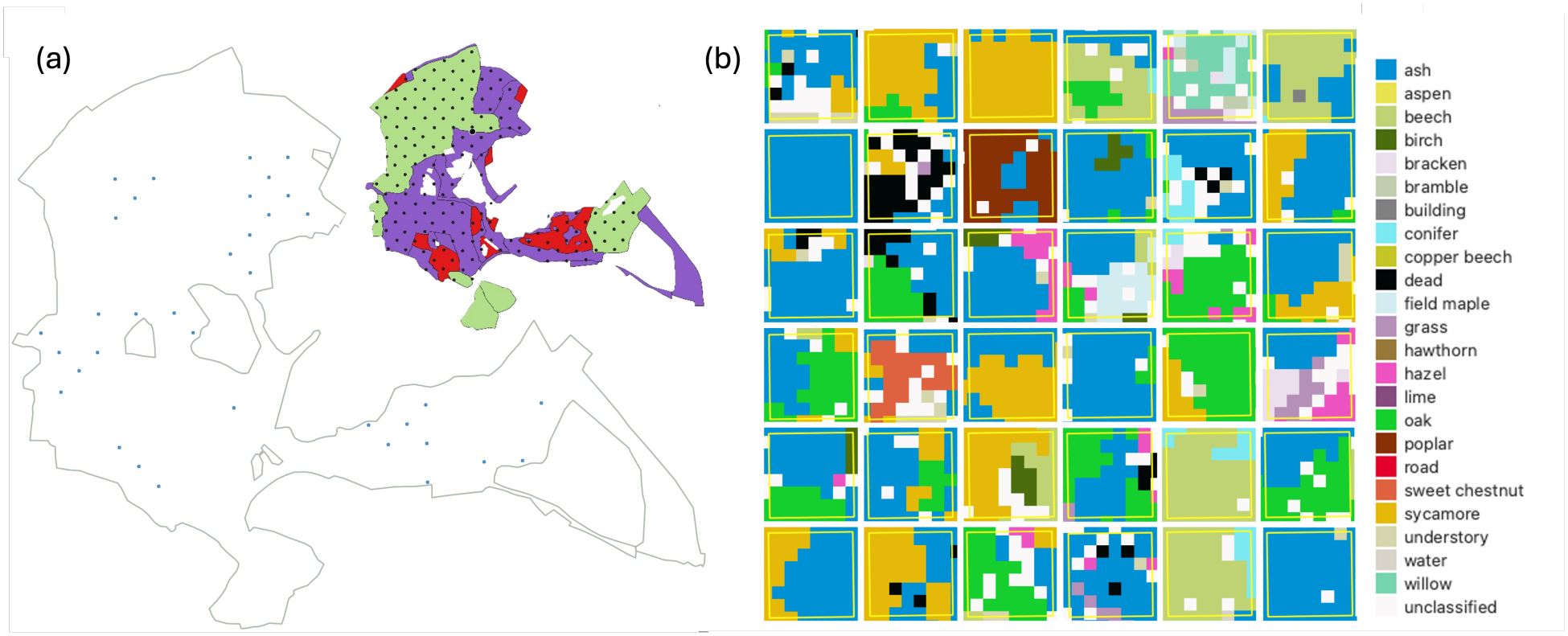
Validation using Dawkins Plot dataset: (a) map showing the sample of 10×10m plots used for validation with the locations of all plots shown in the inset map (green=pre-1800 woodland, purple=19th century additions, red=20th century additions); (b) 2025 post-processed predictions for the tiles within each of the 36 plots (plots outlined in yellow). Inset map showing Dawkins Plot location is reproduced from Kirby 2026, unpublished report.

The canopy species predictor model performed well in detecting the presence of species in the 36 plots, even for more rarely-occurring species such as sweet chestnut, poplar and willow (see Table 6). To test whether the instances that were not detected by the classifier model were due to slight spatial mismatch between the plot locations and predictor map, we expanded the Dawkins plot polygons to 14×14m and re-ran the analyses. The previously missed instances of beech (n=1), conifer (n=2) and oak (n=1) and one of the instances of sycamore were detected by the classifier in these slightly larger polygons. The missed field maple (n=2) and three of the four missed sycamore instances remained undetected. By visually inspecting the the orthomosaics for these plots and reviewing data on stem diameter (which was recorded in the Dawkins Plot surveys), we found that these instances were usually small trees (often *<* 5cm DBH), and/or had canopies below the primary canopy layer. In the ground surveys, species were recorded as contributing to the canopy if they had foliage *>* 2.5m high, but this could be overlapping with higher foliage of other species. As a result, these trees would not be visible in aerial images of the canopy, potentially explaining why some small field maple and sycamore trees were not detected by the classifier model.

**Table 6:** Results from validation test comparing 2025 post-processed canopy model predictions with data on species presence/absence taken from ground surveys (36 10×10m plots distributed across the woodland).

|  | **Stems** |  | **Canopy (across plot diagonal)** |  |
| **Species** | **No. of plots where present** | **No. detected by canopy model** | **No. of plots where present** | **No. detected by canopy model** |
|---|---|---|---|---|
| Ash | 20 | 20 | 25 | 25 |
| Beech | 6 | 6 | 7 | 6 |
| Birch | 2 | 2 | 1 | 1 |
| Conifer | 4 | 3 | 6 | 4 |
| Field maple | 3 | 1 | 2 | 1 |
| Oak | 8 | 8 | 12 | 11 |
| Poplar | 1 | 1 | 1 | 1 |
| Sweet chestnut | 0 | n/a | 1 | 1 |
| Sycamore | 17 | 13 | 16 | 13 |
| Willow | 1 | 1 | 0 | n/a |

## Usage Notes

The 2024 orthomoasic for the one of the five flight areas (Bean Wood, 25 ha) appeared noticeably washed out, possibility due to light conditions during the flight or calibrations during image processing. Visual inspection of the model predictions for this area revealed multiple spurious predictions (e.g. a significant amount of ash and birch was incorrectly predicted as aspen). We therefore recommend that the 2024 predictions for Bean Wood are used with care.

## Data and Code Availability

The Wytham Woods orthomosaics and georeferenced tree species maps (raw and post processed) for 2024 and 2025 and the training dataset are publicly available through Zenodo (DOI: 10.5281/zenodo.24687056). The source code for GeoSpatialVision, an end-to-end geospatial computer vision framework for dataset generation, deep learning training, prediction, and spatial post-processing, is publicly available on GitHub at https://github.com/gvsam7/GeoSpatialVision.

## Author Contributions

G.V. Conceptualisation, designed methodology, designed and curated the spatially explicit dataset, implemented the tiling and model evaluation pipeline, designed validation framework, developed deep learning models and associated repository, developed pre- and post-processing methods for spatial refinement of predictions, and co-wrote manuscript. E.F.C. Conceptualisation, collected data, performed validation analyses and co-wrote manuscript. S.J.C. Coordinated data collection, collected and processed UAV and ground data and edited manuscript. B.C.S. Conceptualisation, obtained funding, designed and supervised project, reviewed and edited manuscript.

## Acknowledgements

This work was funded by UKRI Frontiers grant EP/X024520/1 to BCS. We thank Keith Kirby for providing the Dawkins Plot dataset and Lucy Morley, Stephanie Koolen, Sienna Rattigan, Hannah Glendell, Josh Hill, Libby Chrisp and Thea Primrose for help collecting ground data.

